# Cryo-EM structures of spider and insect vitellogenins repurposed for green camouflage

**DOI:** 10.64898/2026.12.23.776443

**Authors:** Nikita A. Egorkin, Anna D. Burtseva, Anastasiia A. Latypova, Anatoly M. Aleksin, Egor I. Botsmanov, Georgii A. Mingalev, Evgeny I. Klimuk, Huawei Zhang, Vladimir O. Popov, Konstantin M. Boyko, Konstantin V. Severinov, Nikolai N. Sluchanko

**Affiliations:** A.N. Bach Institute of Biochemistry, Federal Research Centre of Biotechnology of the Russian Academy of Sciences, 33 Leninsky prospect, building 1, Moscow 119071, Russia; M.V. Lomonosov Moscow State University, Faculty of Biology, 1 Lenin Hills, building 12, Moscow 119991, Russia; Moscow Center for Advanced Studies, Kulakova Str. 20, Moscow 123592, Russia; Biotech Campus LLC, 16/10 Miklukho-Maklaya Str., Moscow 117437, Russia; Center For AI-Driven Medical Research, Shenzhen Institute of Advanced Technology, Chinese Academy of Sciences, Xueyuan Avenue, 1068, Shenzhen 518055, China; School of Life Sciences, Southern University of Science and Technology, Xueyuan Avenue, 1088, Shenzhen 518055, China; Faculty of Pharmaceutical Sciences, Shenzhen University of Advanced Technology, Shenzhen 518055, China; Institute of Gene Biology, Russian Academy of Sciences, 34/5 Vavilov str., Moscow 119334, Russia

## Abstract

Vitellogenins are essential yet structurally underexplored yolk precursors with diverse functions, including a recently emerged link to green animal coloration. Here, we isolated ∼360 kilodalton pigmenting vitellogenins from two distantly related arthropods, the green spider *Micrommata virescens* and the *Melanchra persicariae* caterpillar, and determined their cryoelectron microscopy structures at 2.2 and 2.8 Å resolution, respectively. Despite only 16% sequence identity, both are homodimeric, gauntlet-shaped lipo-glyco-metallo-proteins, structurally divergent from the recently reported vitellogenin-like ∼80 kilodalton pigment of the bush-cricket *Tettigonia cantans.* All three proteins are dibilinoxanthinins simultaneously binding bilin and xanthophyll with the hallmark dichromophoric absorption sufficient for seamless foliage mimicry, however their chromophore-anchoring sites are entirely different. These findings indicate that vitellogenin scaffolds likely underwent independent repurposing in the evolution of green camouflage across diverse arthropods.

## INTRODUCTION

Vitellogenesis is the central reproduction-related process nearly in all egg-laying animals. It provides the developing embryos with essential nutrients preserved in massive carrier and storage proteins called vitellogenins (Vgs) ^1–3^. Governed by hormonal and neuronal stimuli, Vg synthesis occurs either within ovaries or via peripheral tissues, such as the midgut diverticula in spiders or fat body in insects and ticks ^1,4,5^. Nascent Vg preproteins possess a signal sequence for secretion, undergo extensive loading with lipids, metal ions and other vital ligands and enter the circulation as lipo-glyco-metallo-proteins. Oocytes internalize these complexes via receptor-mediated endocytosis ^6,7^. During peak vitellogenesis, circulating Vg concentrations can reach 100 mg mL^-1^, accounting for up to 90% of the total hemolymph protein ^8,9^. This massive macromolecular payload fuels subsequent embryonic development ^3,10^ and, in certain lepidopteran larvae, is sequestered by the fat body prior to pupation to sustain metamorphosis ^11^. Beyond their ancestral role in nutrient transport, Vgs are pleiotropic proteins that execute diverse non-reproductive functions ^12,13^. In innate immunity, Vgs act as multivalent pattern recognition receptors ^14^ that opsonize viruses, fungi and bacteria, functionally substituting for antibodies in clades that lack them, such as insects ^12,15^. By directly binding bacterial cell-wall components like lipopolysaccharide and peptidoglycans ^16^, Vgs transport these immune elicitors into the oocytes, enabling trans-generational immune priming in offspring ^17^. Additionally, Vgs exhibit robust antioxidant activity by scavenging free radicals across diverse animal taxa ^12,15,18,19^. In social insects like honey bees, Vg expression levels correlate positively with longevity and stress resistance ^20^. Thus, while traditionally categorized as female-specific reproductive factors, Vg functions span broader, sex-independent physiological roles ^12,21^.

Despite the ubiquity of Vgs and their functional multiplicity, mechanistic understanding of Vg pleiotropy and ligand-binding modes has long remained elusive. Even in the honey bee (*Apis mellifera*) - the premier model for Vg biology - the structural architecture of the protein remained uncharacterized until recently ^18^. The cryo-EM structure of the monomeric, ∼200 kDa *A. mellifera* Vg (AmVg) provided a critical structural baseline, yet it was constrained by a modest 3.2 Å resolution and yielded limited insight into bound ligands ^18^. In particular, lipid binding sites in this important transport protein remained poorly defined, likely due to the lack of specificity in lipid anchoring in the spacious hydrophobic cavity of Vg. Beyond insects, our structural and functional understanding of Vg proteoforms in other major arthropod lineages remains virtually blank.

In 2025, a Vg-derived protein was discovered that acts as a *sex-independent* factor enabling green pigmentation in adult bush-crickets, including *Tettigonia cantans* and *Phaneroptera falcata* (Orthoptera: Ensifera) ^22^. Its 1.99 Å crystal structure revealed a ∼80 kDa proteoform comprising three distinct fragments mapped onto the C-terminal half of the Vg gene ^22^. These fragments assemble into a heterohexameric fold that diverges sharply from the larger, non-pigmenting AmVg scaffold ^18^. By simultaneously binding the blue bilin and yellow xanthophyll chromophores, this Vg-derived protein - termed dibilinoxanthinin (DBXN) - generates the intense green hue required for foliage mimicry ^22^. Remarkably, DBXN could not be detected in the vast majority of other green arthropods, which instead utilize variable blends of independent blue and yellow pigments ^22–24^. To resolve how widely DBXN-related macromolecular coloration strategy is deployed across biology, here we focus on sparse observations outside the Ensifera suborder where both blue and yellow spectral absorption coexist within a single protein fraction.

## RESULTS AND DISCUSSION

### Spider dibilinoxanthinin

Green spiders are relatively rare, and understanding their pigmentation is largely restricted by the isolation and partial identification of a peculiar bilin conjugate over 50 years ago ^25^. We collected wild-caught male and female juveniles of the green huntsman spider, *Micrommata virescens* (Clerck 1757) (Arthropoda; Arachnida; Araneae; Sparassidae) (Fig. 1a) and used ammonium sulfate fractionation, size-exclusion chromatography, acidic precipitation and cation-exchange chromatography to purify a water-soluble green protein (Fig. 1b and Supplementary Fig. 1). Its absorption spectrum contained two prominent bands characteristic of bilins (∼680 nm) and carotenoids (400-500 nm) (Fig. 1b), indicating that *M. virescens* exploits DBXN (MvirDBXN) for green camouflage. SDS-PAGE revealed that MvirDBXN comprises two protein bands of ∼90 and ∼100 kDa. The lower band is more heavily N-glycosylated than the upper one, as evidenced by the downward shifts caused by deglycosylation with PNGase F (Fig. 1c).

**Fig. 1.**
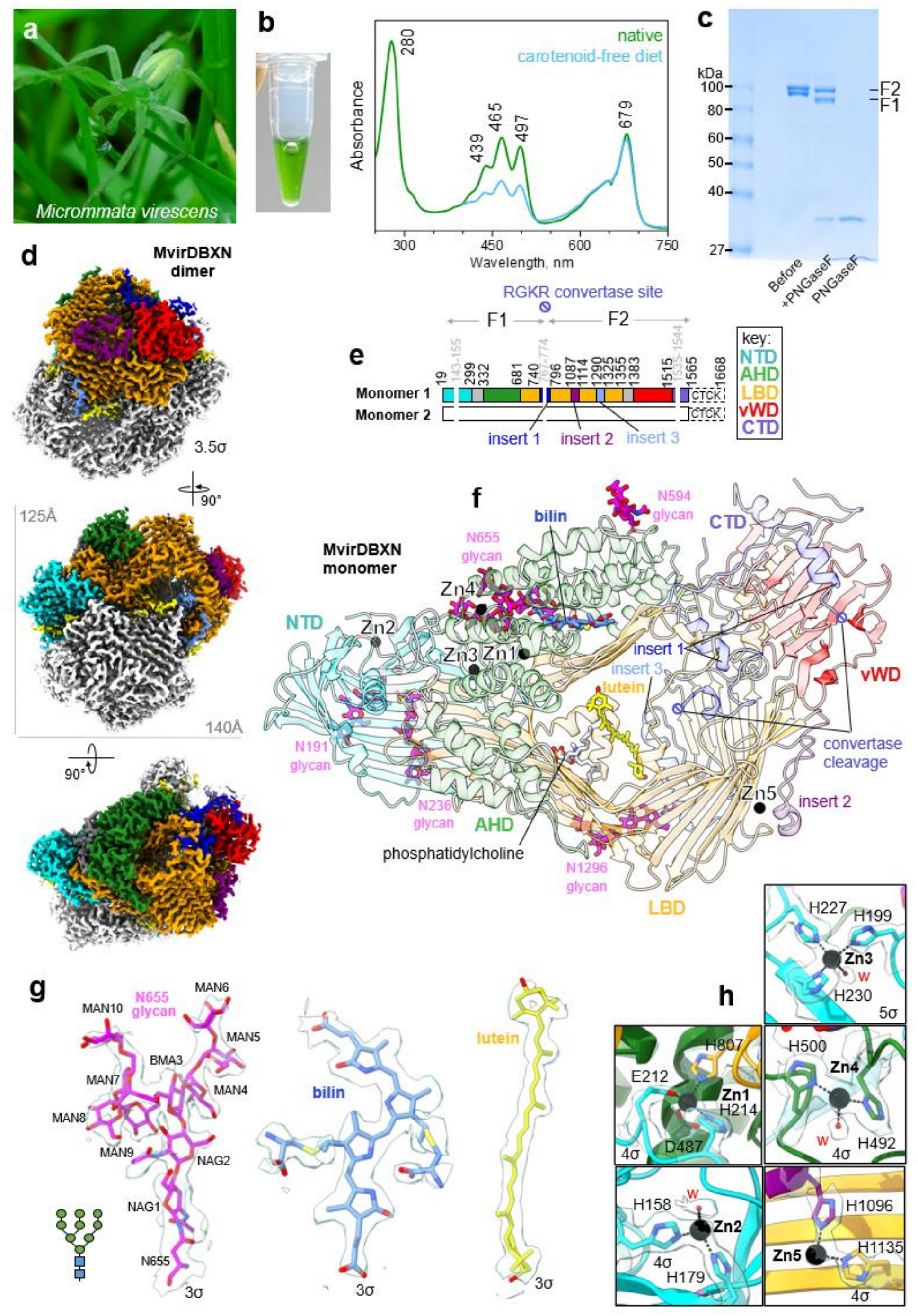
Dibilinoxanthinin from the green huntsman spider. **a**, Green huntsman spider in the wild. **b,** Isolated water-soluble green pigment, MvirDBXN, and its absorption spectrum. Spectrum of MvirDBXN purified from a spider reared on maggots with little carotenoid content is shown for comparison. **c**, SDS-PAGE analysis of purified MvirDBXN before and after deglycosylation by PNGase F. PNGase F was loaded on a separate lane for reference. Protein markers are indicated in kDa, MvirDBXN fragments F1 and F2 are marked. **d,** Cryo-EM map of MvirDBXN dimer contoured at 3.5σ shown at different views. One monomer is color-coded according to the key provided in panel e, the second monomer is white. Yellow corresponds to non-protein densities (ligands and glycans). **e,** The domain structure of MvirDBXN with the same color-coding as in panel d. N-terminal domain (NTD), α-helical domain (AHD), lipid-binding domain (LBD), von Willebrand domain (vWD) and C-terminal domain (CTD) are indicated. The C-terminal cystine-knot (CTCK) domain (dashed rectangle) is not seen in the structure despite being present in the MvirDBXN transcript. Mapping of the F1 and F2 fragments resulting from Vg processing and the predicted convertase site are shown on top. **f,** Cartoon representation of MvirDBXN monomer with the semitransparent domains shown in the same colors as in panels d,e. Domains, metal ions, glycans, lipids and chromophores are indicated. **g,** Exemplary cryo-EM densities for ligands and their interpretation by stick models for N655 glycan, bilin and lutein. **h,** Zn coordination sites within MvirDBXN. Contour levels of the cryo-EM map are indicated.

Intriguingly, the 400-500 nm absorption of MvirDBXN isolated from a spider reared on a carotenoid-free diet was strongly depressed, suggesting a dietary origin for these carotenoids (Fig. 1b). Notably, DBXN-like green pigments were not found in two non-Sparassidae green spiders, *Ebrechtella tricuspidata* and *Dolomedes fimbriatus* (Supplementary Fig. 1).

To gain insight into the structural basis for the green pigmentation by MvirDBXN, we determined its cryo-EM structure at 2.2 Å resolution (Fig. 1d, Supplementary Table 1, Supplementary Fig. 2, and Supplementary Movie 1). Because structure determination required knowledge of the protein sequence and the *M. virescens* genome is not sequenced, we isolated total mRNA from a green adult female *M. virescens* and performed a transcriptome shotgun assembly, which we deposited at the NCBI (TSA accession GLNE00000000; BioProject accession PRJNA1456509). Among three sequenced and deposited body parts (abdomen, cephalothorax, leg), the MvirDBXN transcript was discovered only in the abdomen and corresponded to a Vg-like protein.

The MvirDBXN structure revealed a homodimer measuring 125×140×125 Å in size, resembling a pair of boxing gloves or gauntlets in shape (Fig. 1d). Based on sequence analysis, MvirDBXN is predicted to be a secreted glycoprotein (Supplementary Fig. 3). We traced 1,516 residues in each monomer, covering 92% of the secreted Vg sequence (Table 1) and revealing a complex, multidomain protein architecture (Supplementary Fig. 4). The β-stranded N-terminal domain (NTD) forms the cuff of the gauntlet, followed by the α-helical domain (AHD) that embraces the curved β-stranded lipid-binding domain (LBD) like a thumb. The curved LBD surrounds a spacious cavity and terminates at the von Willebrand domain (vWD) and the C-terminal domain (CTD), which together resemble the unseparated fingers of the gauntlet (Fig. 1d-f and Supplementary Fig. 4). At least three structurally distinct protruding segments within the LBD, each composed of loop and single-helical elements and therefore termed here inserts 1-3, decorate the LBD exterior (insert 2 and insert 3) or contribute to the interaction with the vWD (insert 1; Fig. 1f and Supplementary Fig. 4). We observed no density for the C-terminal cystine-knot (CTCK) domain present in the MvirDBXN transcript (Supplementary Fig. 3). This domain of unclear function was previously implicated in dimerization of the coloration-unrelated, otherwise monomeric AmVg ^18^, yet no dimerization was later found for its homologous CTCK domain from mosquito both in vitro and ex vivo ^26^. The overall MvirDBXN subunit architecture resembles that of AmVg (PDB 9ENR ^18^), although multiple dissimilarities lead to high RMSD of 7.86 Å upon aligning 1,373 Cα atoms (Table 1 and Supplementary Fig. 4, Supplementary Fig. 5).

**Table 1.**
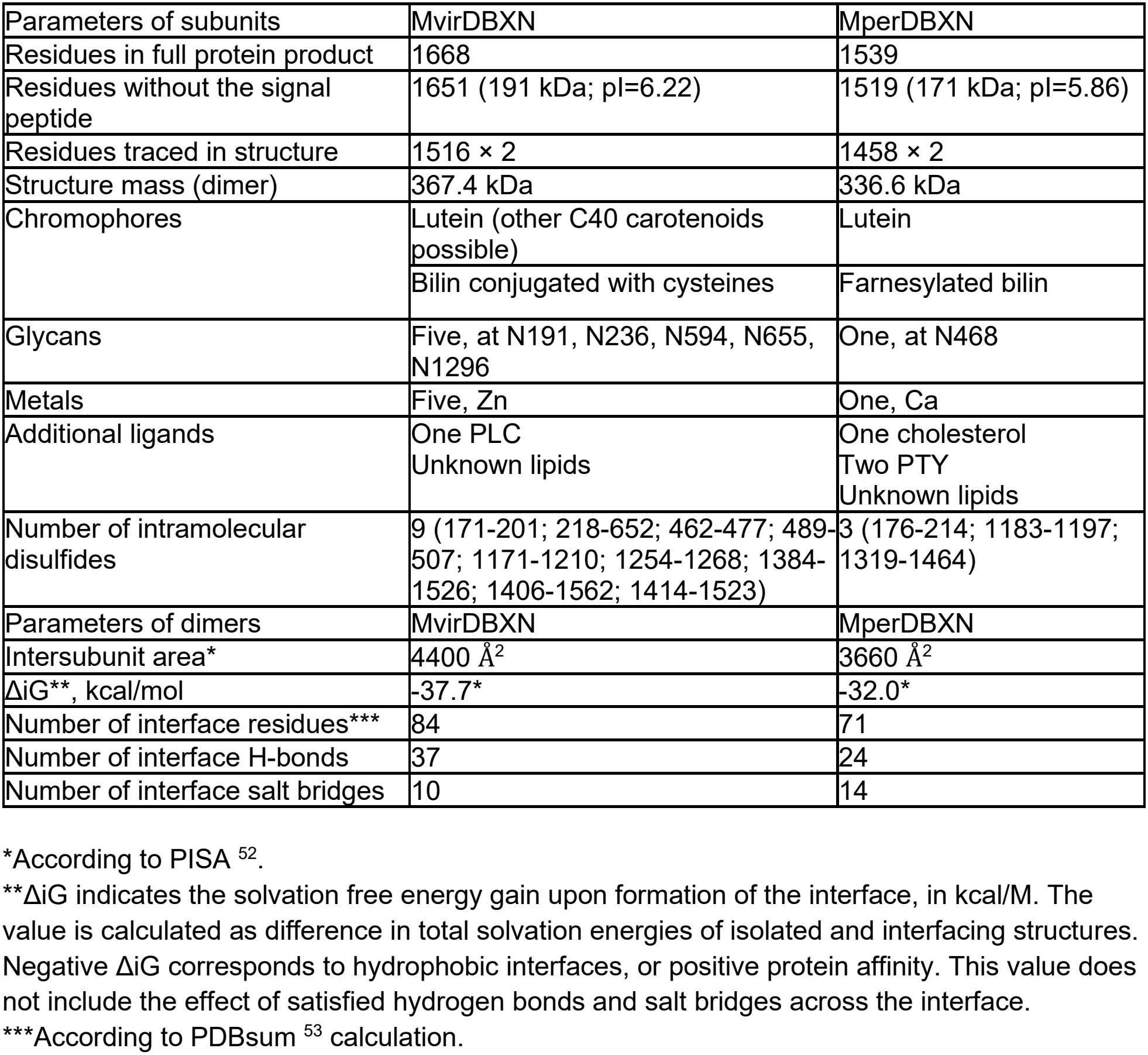
Properties of resolved dibilinoxanthinins.

| Parameters of subunits | MvirDBXN | MperDBXN |
|---|---|---|
| Residues in full protein product | 1668 | 1539 |
| Residues without the signal peptide | 1651 (191 kDa; pI=6.22) | 1519 (171 kDa; pI=5.86) |
| Residues traced in structure | 1516 × 2 | 1458 × 2 |
| Structure mass (dimer) | 367.4 kDa | 336.6 kDa |
| Chromophores | Lutein (other C40 carotenoids possible) | Lutein |
|  | Bilin conjugated with cysteines | Farnesylated bilin |
| Glycans | Five, at N191, N236, N594, N655, N1296 | One, at N468 |
| Metals | Five, Zn | One, Ca |
| Additional ligands | One PLC<br>Unknown lipids | One cholesterol<br>Two PTY<br>Unknown lipids |
| Number of intramolecular disulfides | 9 (171-201; 218-652; 462-477; 489-507; 1171-1210; 1254-1268; 1384-1526; 1406-1562; 1414-1523) | 3 (176-214; 1183-1197; 1319-1464) |
| Parameters of dimers | MvirDBXN | MperDBXN |
| Intersubunit area* | 4400 Å<sup>2</sup> | 3660 Å<sup>2</sup> |
| ΔiG**, kcal/mol | -37.7* | -32.0* |
| Number of interface residues*** | 84 | 71 |
| Number of interface H-bonds | 37 | 24 |
| Number of interface salt bridges | 10 | 14 |

\*According to PISA <sup>52</sup>.
\*\*ΔiG indicates the solvation free energy gain upon formation of the interface, in kcal/M. The value is calculated as difference in total solvation energies of isolated and interfacing structures. Negative ΔiG corresponds to hydrophobic interfaces, or positive protein affinity. This value does not include the effect of satisfied hydrogen bonds and salt bridges across the interface.
\*\*\*According to PDBsum <sup>53</sup> calculation.

Mass-spectrometry analysis indicated that each MvirDBXN subunit is glycosylated at residues N191, N236, N594, N655, and N1296 by branched, 11-membered glycans composed of two N-acetyl glucosamine and nine mannose moieties (Fig. 1f,g, Supplementary Fig. 6) ^27^. Well-resolved cryo-EM density supports the placement of three (at N594) to ten (at N655) out of the eleven sugar moieties at five predicted N-glycosylation sites, whereas one predicted site (N1289) is unglycosylated (Fig. 1f and Supplementary Figs 3 and 6). The distribution of these N-glycosylation sites in MvirDBXN (Fig. 1f and Supplementary Fig. 3) allows the assignment of protein bands on SDS-PAGE to the N-terminal F1 (heavily glycosylated band) and C-terminal F2 (lightly glycosylated band) protein parts (Fig. 1c,e). This split likely results from Vg processing into 86 and 93 kDa fragments at a furin-like site ^766^KRGKR^770^ (Supplementary Fig. 3) that matches the consensus motifs (R/K)X(R/K)R or RXXR ^6,7^. The corresponding segment maps onto the middle of the insert 1 (Fig. 1f).

Furthermore, we detected five metal atoms bound within distinct regions of each MvirDBXN monomer; based on coordinating residues involving histidines they likely correspond to zinc (Fig. 1h), a metal abundantly found in arthropodan Vgs ^28^ including AmVg ^18^.

Each MvirDBXN monomer contains a massive, 41,895 Å^3^ hydrophobic cavity surrounded by the β-sheet of the LBD (Supplementary Fig. 7). The cavity accommodates bound molecules of a single xanthophyll and, most likely, phosphatidylcholine (Fig. 1f). At a lower contour level, the density map suggests the presence of additional lipid molecules (Supplementary Fig. 7). Given the size of this cavity and the average volume of a phospholipid molecule (∼1,200 Å^3^ ^29^), we estimate that each MvirDBXN subunit carries up to 35 lipid molecules. Taking the average phospholipid mass of 800 Da, we estimate that MvirDBXN can carry up to 28 kDa of lipids, or 15.2% of its weight, which coincides with earlier independent estimates ^30^. Comparison with the low-density apolipoprotein B structure ^31^ suggests that Vg is a very high-density lipoprotein, providing an intriguing link between DBXN and chromophorylated very high-density lipoproteins from historical studies ^32,33^.

In the cavity of MvirDBXN, one lutein molecule is anchored in a well-defined position; whereas a bilin molecule occupies a distinct, amphipathic binding site located entirely outside of the lipid-binding cavity (Fig. 1f, vide infra).

### Lepidopteran dibilinoxanthinin

Although it has been known for over a century ^34^ that the green coloration of many caterpillars is largely dictated by their hemolymph and shifts substantially with diet, the nature of these green pigments have remained elusive. We applied a similar purification strategy as for the spider and isolated soluble green protein from wild-caught green caterpillars of *Melanchra persicariae* (Arthropoda; Insecta; Lepidoptera; Noctuidae) (Fig. 2a). This pigment could be purified both directly from hemolymph or from the body remainder. Its absorption spectra displayed the characteristic bilin and xanthophyll bands required for foliage mimicry, qualifying the protein as DBXN (Fig. 2b). Consistent with a predicted Vg processing site at ^386^RSSK^389^ in the AHD, MperDBXN exhibited two bands on SDS-PAGE of ∼40 and ∼125 kDa, corresponding to F1 and F2 fragments, of which only the latter was N-glycosylated according to PNGase F treatment (Fig. 2c).

**Fig. 2.**
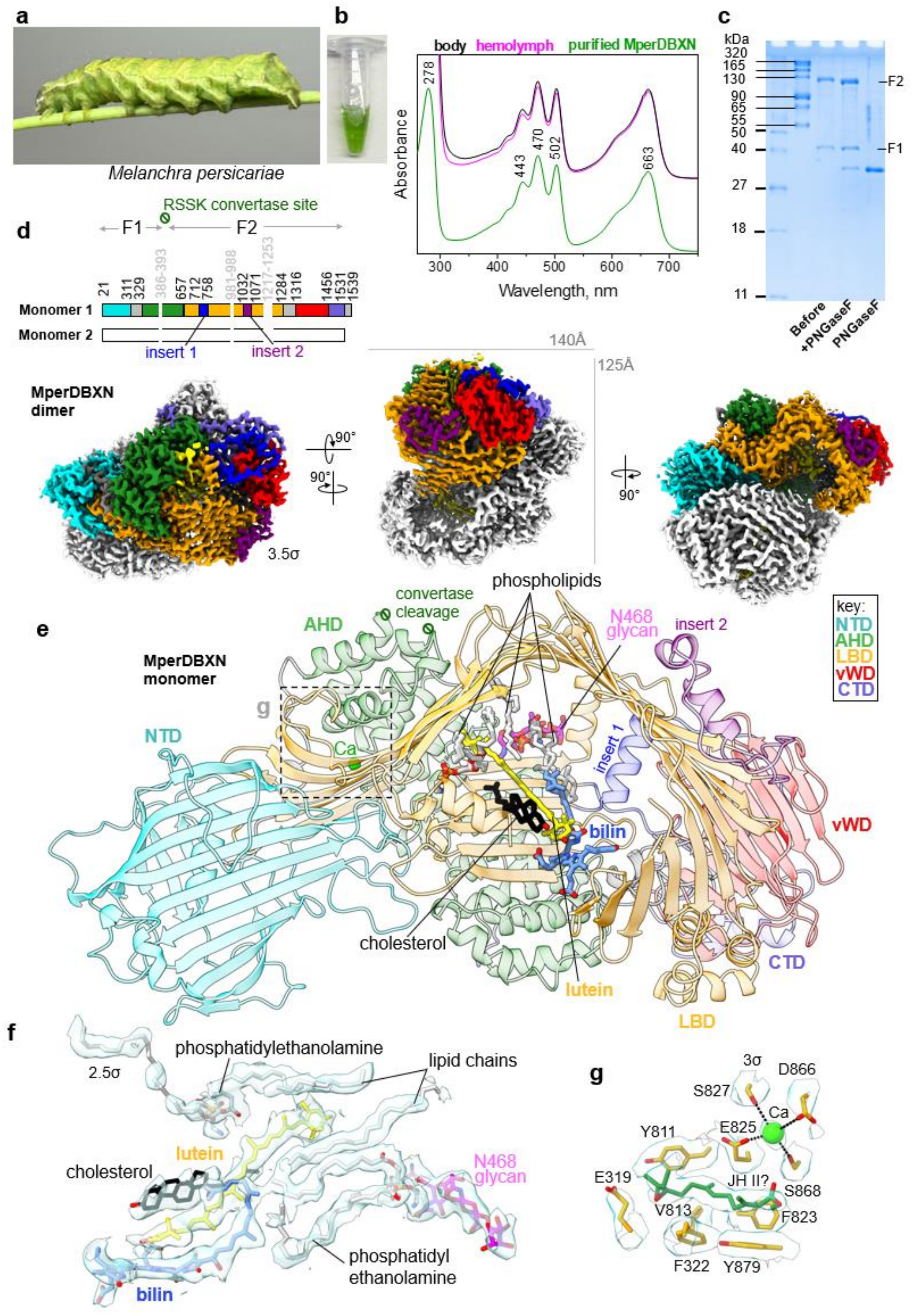
Dibilinoxanthinin from the green dot moth caterpillar. **a,** *M. persicariae* caterpillar on a stalk. **b,** Isolated water-soluble green pigment, MperDBXN, and its absorption spectrum. Spectra of intact *M. persicariae* hemolymph and soluble extract from the rest of the body are shown for comparison. **c,** SDS-PAGE analysis of purified MperDBXN before and after deglycosylation by PNGase F. PNGase F is shown by black arrow, glycosylated MperDBXN bands are shown by magenta arrows, nonglycosylated bands are shown by green arrows. Protein markers are indicated in kDa, MperDBXN fragments F1 and F2 are marked. **d**, Cryo-EM map of MperDBXN dimer contoured at 3.5σ shown at different views. One monomer is color coded according to the key provided, the second monomer is white. Bright yellow corresponds to non-protein densities (ligands and glycans). The domain structure of MperDBXN is shown above the cryo-EM maps. The domain coloring and designations repeat those in Fig. 1. MperDBXN lacks the CTCK domain. Mapping of the F1 and F2 fragments resulting from Vg processing and the predicted convertase site are shown on top. **e,** Cartoon representation of MperDBXN monomer with the domains shown in the same colors as in panel d. Domains, ions, glycans, lipids and chromophores are indicated. **f,** Exemplary cryo-EM densities for ligands and their interpretation by stick models for bilin, lutein, N468 glycan and several lipids. **g,** Putative sites for binding Ca and juvenile hormone within MperDBXN. Although extra density can be satisfactorily interpreted as juvenile hormone II, it was not modelled in the final structure of MperDBXN due to uncertainty. Contour levels of the cryo-EM map are indicated.

To reveal molecular detail, we determined MperDBXN structure by cryo-EM at 2.8 Å resolution (Fig. 2d, Supplementary Table 1, Supplementary Fig. 2 and Supplementary Movie 1). MperDBXN forms a homodimer structurally homologous to MvirDBXN (TM-score=0.82), despite sharing only 16% sequence identity. Monomer-to-monomer alignment of 1,329 Cα atoms yielded an RMSD of 5.93 Å, revealing a subtly shifted relative orientation of subunits within the dimer and a distinct monomeric conformation compared to the spider homolog (Supplementary Fig. 5). We traced 1,458 residues per MperDBXN subunit, covering 96% of the secreted Vg sequence (Table 1). MperDBXN shares the same multidomain architecture as MvirDBXN but features a longer, disordered CTD, a fully resolved insert 1 within the LBD (Fig. 2e and Supplementary Fig. 4), and only three disulfide bridges instead of nine resolved in MvirDBXN (Supplementary Fig. 8). No CTCK domain sequence was detected in the MperDBXN transcript (Supplementary Fig. 3), indicating that its function became dispensable in this lepidopteran DBXN, which permitted its loss. Furthermore, despite harboring six predicted N-glycosylation sites, MperDBXN is glycosylated exclusively at N468. This site is resolved in the cryo-EM map as two N-acetylglucosamine and one mannose moieties (Fig. 2e). Notably, glycosylation sites share no conservation between MvirDBXN and MperDBXN (Supplementary Fig. 3).

The interior LBD cavity of MperDBXN is the smallest among the three characterized Vgs (30,957 Å^3^ vs 50,110 Å^3^ in AmVg, Supplementary Fig. 7), indicating a lower lipid-binding capacity. Indeed, taking the average lipid mass and volume we estimate that in the conformation captured by cryo-EM MperDBXN can accommodate only up to 26 lipid molecules, or 12.3% by its weight. Still, the MperDBXN cavity is lined with hydrophobic residues and contains numerous lipid-associated densities (Supplementary Fig. 7). Based on substantially different cavity volumes in MvirDBXN, MperDBXN, and AmVg, we hypothesize that Vgs can undergo conformational expansion of the LBD β-sheet to accommodate various lipid payload, in a manner similar to apolipoprotein B ^31^.

In the MperDBXN cavity, we identified distinct binding sites for one bilin, one xanthophyll, one cholesterol and two phosphatidylethanolamines (Fig. 2e,f). The structure revealed an unusual ligand arrangement wherein a xanthophyll molecule intercalates directly between cholesterol and bilin (Fig. 2e,f, vide infra).

In addition to lipids, we identified a potential Ca-binding site within MperDBXN, characterized by a clear density coordinated by the side chains of E825, D866, S868, S827 (Fig. 2g). To our knowledge, calcium was not reported as a metal bound by invertebrate Vgs; however, the context of this site is not optimal for Zn binding, and we could not find other sites in MperDBXN that could coordinate this metal, abundantly present in invertebrate Vgs, including AmVg and MvirDBXN. Unassigned cryo-EM density adjacent to the tentative Ca-binding region in MperDBXN suggested binding of an additional hydrophobic ligand, whose molecular envelope corresponds well to juvenile hormone (JH) (Fig. 2g). JHs govern vitellogenesis and is sequestered by insect Vgs to avoid premature degradation by esterases ^35,36^. While this assignment matches the structural envelope and physiological context, we omitted JH from the final atomic model pending further biochemical validation.

### Dimerization of dibilinoxanthinins

Cryo-EM revealed that distantly homologous MvirDBXN and MperDBXN adopt dimeric states, whereas AmVg is monomeric ^18^. The MvirDBXN subunit interface is highly stable, burying 4,400 Å^2^ across 84 residues from all domains except the CTD (Fig. 3a). This interface features 10 salt bridges, 37 H-bonds (Table 1), and scattered hydrophobic patches (Fig. 3b), yielding a solvation energy gain of -37.7 kcal mol^-1^. Conversely, the MperDBXN dimer possesses a smaller interface (3,660 Å^2^) involving 71 residues primarily from the NTD and AHD (Fig. 3a and Table 1). Like MvirDBXN, the MperDBXN interface exhibits hydrophobic patches and an electrostatic potential distribution that aligns closely with spider DBXN but diverges from the non-pigmenting insect AmVg (Fig. 3a,b). The equivalent region in AmVg is strongly positively charged and involved in membrane binding ^37^; this charge likely drives electrostatic repulsion, preventing dimerization. Because the extensive DBXN dimeric interface spans multiple domains, dimerization might sterically hinder recognition by Vg receptors. We hypothesize that dimeric DBXN evades oocyte internalization to remain available as a body colorant.

**Fig. 3.**
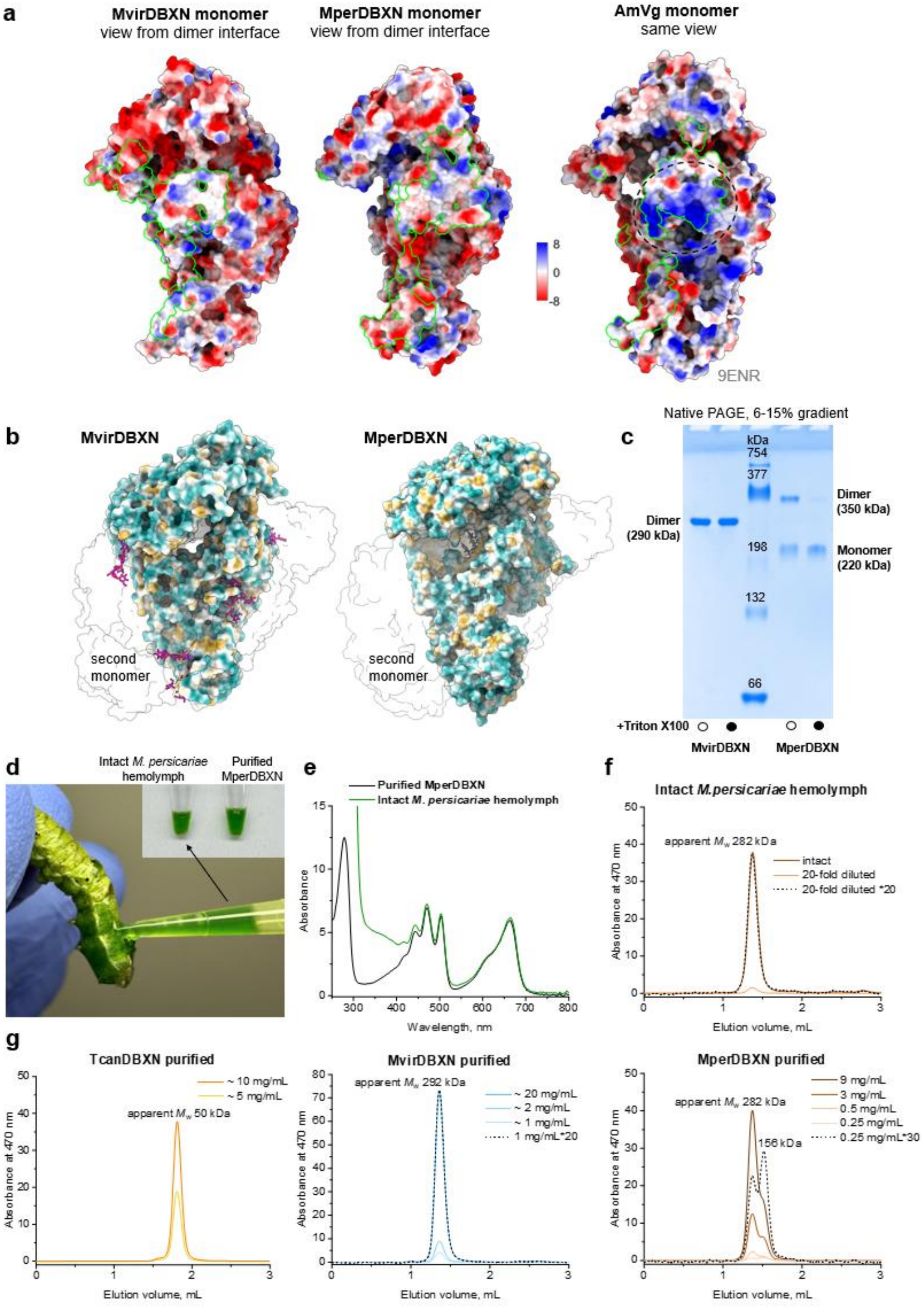
Dimerization of dibilinoxanthinins. **a.** Electrostatic potential distribution on the surface of MvirDBXN, MperDBXN and AmVg subunits. Values of the Coulombic potential are colored according to the gradient scale from -8 kT/e to 8 kT/e, as calculated by the ABPS plug-in of ChimeraX. The green silhouette indicates the dimer interface area calculated in MvirDBXN and MperDBXN using ChimeraX as residues on the illustrated subunit located at a distance of <5 Å from atoms of the second subunit, which is invisible. For AmVg monomer (PDB 9ENR), we first overlaid MperDBXN dimer and then selected residues of AmVg that are 5 Å or closer to atoms of the second Vg subunit. The strongly positively charged area on the AHD of AmVg that is markedly different from the corresponding regions in MvirDBXN and MperDBXN is encircled by the dashed line. **b**. Surface representation of MvirDBXN and MperDBXN monomers with hydrophobicity mapping according to the default coloring scheme of ChimeraX (hydrophobic regions are yellow, polar regions are cyan). The interacting subunit is shown by transparent white surface. **c**. Native PAGE analysis of MvirDBXN and MperDBXN in the absence or presence of Triton X-100 in the samples. Molecular masses of calibrant proteins are indicated in kDa. The apparent Mw values for DBXNs are indicated in parentheses. **d**. A photograph showing extraction of the green caterpillar hemolymph. Insert shows tubes with the clarified hemolymph and equal concentration of freshly purified MperDBXN. **e**. Absorbance spectra of these two samples. **f**. SEC profile of intact caterpillar hemolymph and its 20-fold dilution. Dashed line corresponds to the diluted profile multiplied by 20. **g**. SEC profiles of the purified samples of TcanDBXN, MvirDBXN and MperDBXN at different protein concentrations loaded on the column.

To determine if dimerization occurs in solution at physiological concentrations, we performed native PAGE and size-exclusion chromatography (SEC). On native PAGE, MvirDBXN migrated as a single ∼290 kDa band unaffected by Triton X-100 (Fig. 3c). Although native PAGE mobility can underestimate the sequence-calculated dimeric weight (359 kDa) due to shape and glycan effects, this value substantially exceeds the monomeric weight, confirming a stable native dimer. Purified MperDBXN resolved into two bands at 350 and 220 kDa (calculated monomeric weight: 170 kDa); Triton X-100 treatment disrupted the 350-kDa band, indicating detergent-induced monomerization (Fig. 3c).

Next, we quantified physiological abundance by matching the visible absorbance of purified MperDBXN to intact *M. persicariae* hemolymph (Fig. 3d,e). This placed MperDBXN hemolymph concentration at ∼9 mg mL^-1^, with MvirDBXN estimated to be nearly twice as abundant. At high concentrations matching the hemolymph, SEC of MperDBXN in hemolymph yielded a single dimeric peak (apparent *M*_w_: 282 kDa) that resisted 20-fold dilution (Fig. 3f). However, the purified MperDBXN sample displayed a 156-kDa monomeric shoulder that became dominant upon dilution, whereas purified MvirDBXN maintained a stable 292-kDa dimeric peak (Fig. 3g).

Collectively, these data show that MvirDBXN dimers are more stable than MperDBXN dimers, correlating with their more extensive structural interface. Nonetheless, both DBXNs predominate as dimers in native hemolymph, mirroring very high-density lepidopteran lipoproteins ^33^. The underestimated apparent *M*_w_ on SEC appears typical for Vg-derived DBXNs; for instance, the ∼80-kDa TcanDBXN ^22^ similarly shifted to an apparent *M*_w_ of ∼50 kDa under identical conditions (Fig. 3g).

### Chromophores

To aid cryo-EM density interpretation, we employed high-performance liquid chromatography (HPLC) and mass spectrometry to determine the chemical identity of the chromophores bound to MvirDBXN and MperDBXN (Fig. 4 and Supplementary Fig. 9). While the xanthophyll in MperDBXN unequivocally corresponded to lutein (Fig. 4a,b) -the carotenoids extracted from MvirDBXN were more heterogenous, incorporating minor chemical variants with longer HPLC retention times than lutein (Fig. 4b). The relative proportions of these forms varied among individual spider specimens (Supplementary Fig. 9). Using absorption spectra and mass spectrometry, we identified the second most abundant carotenoid peak in MvirDBXN as β-cryptoxanthin (*m/z*=552.433) (Fig. 4c). Interestingly, while β-cryptoxanthin was highly abundant within the spider body tissues, it was comparatively depleted in MvirDBXN (Supplementary Fig. 9). This discrepancy implies a selective ligand-filtering or preferential loading mechanism biased toward lutein during Vg assembly in *M. virescens*. Structural analysis of the minor xanthophyll peaks revealed them to be less-oxygenated derivatives of lutein and zeaxanthin (Supplementary Fig. 9). Given its vast relative abundance, lutein was selected for atomic modeling within the final MvirDBXN structure.

**Fig. 4.**
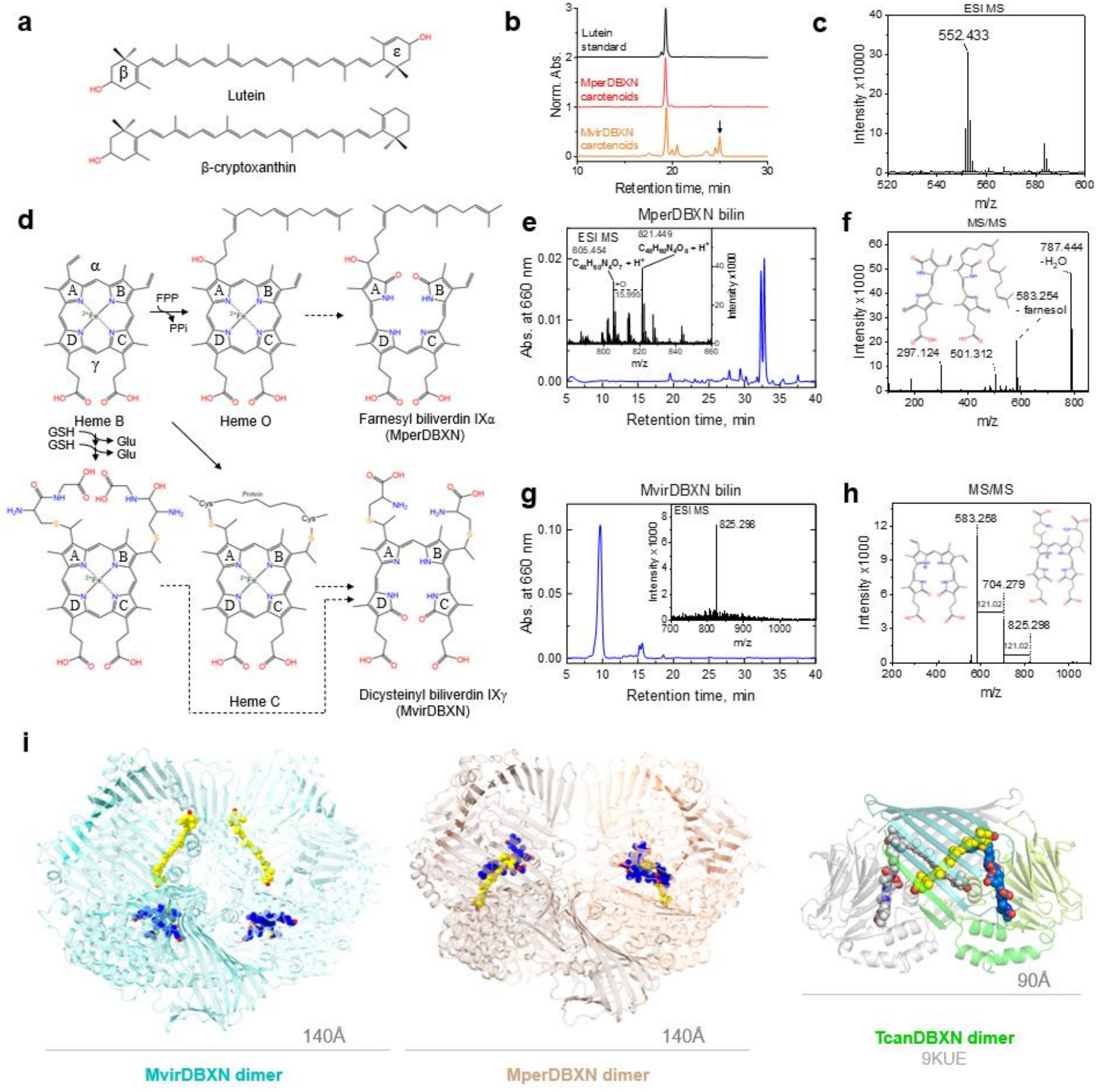
Chromophores in spider and lepidopteran dibilinoxanthinins. **a,** Structures of lutein (the major xanthophyll of both DBXNs) and β-cryptoxanthin (also present in MvirDBXN). **b,** HPLC profiles of carotenoids extracted from purified MperDBXN and MvirDBXN. An arrow indicates the latest eluting carotenoid among those bound to MvirDBXN. **c**, Identification of this carotenoid as β-cryptoxanthin by ESI/MS. **d,** Bilins bound to DBXNs and tentative biochemical means of their formation via farnesylation at pyrrole A ring (MperDBXN bilin) or cysteinylation at pyrrole rings A and B (MvirDBXN bilin). A less probable covalent association of the precursory heme at two cysteine residues in a protein intermediate that would provide for a doubly cysteinylated tetrapyrrole such as that found in MvirDBXN is also shown. **e,** HPLC profile of MperDBXN bilin (blue line) and its ESI/MS analysis (insert). **f,** Fragmentation MS/MS spectrum of the MperDBXN bilin confirming its structure including farnesylation. **g,** HPLC profile of MvirDBXN bilin (blue line) and its ESI/MS analysis (insert). **h,** Fragmentation MS/MS spectrum of the MvirDBXN bilin confirming its structure including the presence of two cysteine moieties. **i,** Distinct location of luteins (yellow) and bilins (blue) in the cryo-EM structures of MvirDBXN (tints of cyan) and MperDBXN dimers (tints of brown). Peculiar location of luteins and bilins in the crystal structure of TcanDBXN (PDB 9KUE) is shown for comparison (one protomer and its chromophores are colored by tints of green (bilin is blue, lutein is yellow), the second protomer and its chromophores are grey). The largest dimension of the three structures is indicated below.

In stark contrast, the bilin molecules bound by MperDBXN and MvirDBXN proved to be radically different in both chemical structure and biosynthetic origin (Fig. 4). The MperDBXN bilin (*m/z*=805.454) possesses a characteristic farnesylated tail that shifts its HPLC retention time and yields a highly specific MS/MS fragmentation fingerprint (Fig. 4e,f) suggesting its formation via oxygenolytic opening of the porphyrin ring of a heme O precursor within *M. persicariae* caterpillars (Fig. 4d) ^38^. Notably, the MperDBXN bilin lacks a hydroxyl on pyrrole ring D, structurally distinguishing it from the farnesylated bilin found in *T. cantans*, which is generated via a heme A precursor instead ^22,39^. However, we cannot entirely rule out that a heme A derivative bearing this pyrrole hydroxyl represents an additional natural ligand variant of MperDBXN, as this specific bilin architecture has been documented within Noctuidae ^33^, and the structural geometry of the MperDBXN bilin-binding site cannot differentiate between the two forms (vide infra). Consequently, the MperDBXN chromophore is formally classified as farnesyl hydroxybiliverdin IXα, a pigment that appears to be Noctuoidea-specific among lepidopterans ^40^.

Conversely, the MvirDBXN bilin (*m/z*=825.298) is unfarnesylated, water-soluble, and elutes early during HPLC separation. Historical attempts to determine structure of the *Micrommata* bilin assumed it was conjugated with a peptide or sugar ^25^. We show that it is covalently modified by a L-cysteine residue on both pyrrole rings A and B (Fig. 4d,g,h). The chemical structure of this dicysteinyl biliverdin IXγ suggests it originates from a heme B precursor that becomes covalently anchored to a polypeptide scaffold via two cysteine linkages -akin to c-type cytochromes ^41^ -followed by enzymatic excision and porphyrin ring cleavage of the intermediate heme C. Alternatively, this pathway may proceed through consecutive reactions where heme B conjugates with two glutathione molecules, which subsequently undergo glutamate and glycine cleavage to leave cysteinyl adducts that are opened by a specialized heme oxygenase, mirroring a pathway active in certain blood-sucking insects (Fig. 4d) ^42^. As a consequence of these divergent biosynthetic mechanisms, MvirDBXN and MperDBXN bind entirely different systems of linearized tetrapyrrole rings, with a B-C-D-A alignment in MperDBXN and a C-B-A-D alignment in MvirDBXN -which fundamentally reflects the specific cleavage of the methine bridges at the α and γ positions, respectively (Fig. 4d).

### Distinct chromophore-binding sites in dibilinoxanthinins

In addition to dissimilar biochemical pathways that produce bilins specifically accumulated in distinct positions in spider and insect DBXNs (Fig. 4d), the topologies of bilins and luteins differ not only between the spider and caterpillar proteins, but also when compared against the fragmented DBXN of the bush-cricket *T. cantans* ^22^ (Fig. 4i). Together, this trio of bilin-xanthophyll coordinate pairs occupy entirely non-overlapping topological positions within the Vg core (Fig. 4i), suggesting an independent evolutionary origin of the dichromophoric Vgs.

While lutein molecules in both MvirDBXN and MperDBXN are found in the hydrophobic lipid-binding cavities, they occupy two non-equivalent binding sites (Fig. 5a,b) that apparently lock distinct lutein conformations: the one in MperDBXN exhibits an effective π-system conjugation, with all ten conjugated double bonds and three adjacent methyl groups in plane, similar to the lutein conformation in TcanDBXN (Fig. 5c). This is achieved by the β-ionone ring adopting s-trans^C^^6-C^^7^ configuration in TcanDBXN and MperDBXN, in contrast to s-cis^C^^6-C^^7^ configuration observed in MvirDBXN, which simultaneously brings the tenth double bond of its β-ionone carotenoid ring out of plane (Fig. 5c). The opposite ε-ring of lutein in all three DBXNs is also rotated differently, but its double bond is unconjugated and less important for spectral characteristics. The difference in the lutein configuration translates into the absorbance spectrum features: both insect DBXNs with the nearly planar π-system and ten effectively conjugated double bonds have the largest (and identical) red-shift from 447 to 469 nm and pronounced vibronic structure compared with unbound lutein in acetone (Fig. 5d). The lutein spectrum in MvirDBXN also has the pronounced vibronic structure, typical of specialized carotenoid-binding proteins such as BmCBP ^43^ and suggestive of restricted vibrational modes in the bound carotenoid conformation. However, the red-shift induced by lutein binding to MvirDBXN (from 447 to 465 nm) is smaller than in MperDBXN and TcanDBXN (Fig. 5d), in line with the distinct lutein conformations observed (Fig. 5c). Thus, all DBXNs induce strong optical response resulting from and indicating specific anchoring of the xanthophylls rather than their delocalized floating in the lipid-binding cavity.

**Fig. 5.**
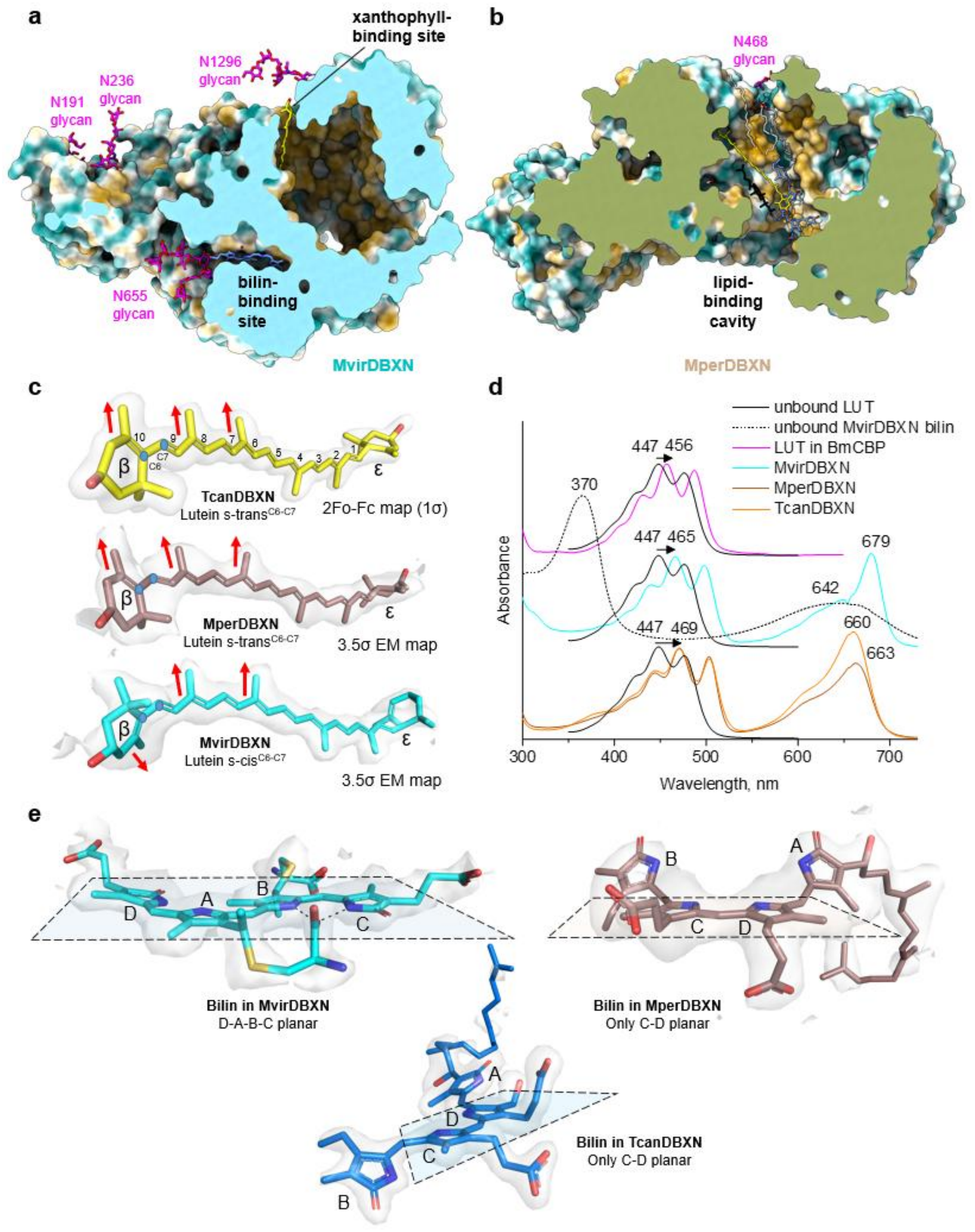
Distinct chromophore conformations and optical response in dibilinoxanthinins. **a,b**. Sections of the MvirDBXN (**a**) and MperDBXN (**b**) monomer structure (shown by surface colored by hydrophobicity) revealing the location of xanthophyll (yellow sticks), bilin (blue sticks), cholesterol (black sticks) and other lipid molecules (grey sticks), all in standard heteroatom coloring. Glycans are shown by magenta sticks and labeled. **c**. Conformation of lutein molecules in the crystal structure of TcanDBXN (PDB 9KUE) ^22^, and cryo-EM structures of MvirDBXN and MperDBXN. Arrows indicate pivotal positioning of the β-ionone ring that determines conjugation of the tenth double bond with the π-system (ten bonds are numbered for the TcanDBXN lutein) via ring rotation over the C6-C7 bond highlighted by blue circles. Density maps supporting isomer conformations are shown with the corresponding contour levels. **d**. Comparison of the absorbance spectra of MvirDBXN, MperDBXN, TcanDBXN. Reference absorbance spectra of lutein in acetone and in BmCBP, and of bilin extracted from MvirDBXN, are provided. Arrows indicate red-shifts accompanying lutein binding to specific proteins. **e**. Conformation and co-planarity of the pyrrole rings of bilins in MvirDBXN, MperDBXN and TcanDBXN (shown with density maps with the same contour levels as above).

Conversely, consistent with all four co-planar pyrrole rings D-A-B-C of MvirDBXN bilin versus only two central rings C-D co-planar in case of MperDBXN and TcanDBXN (Fig. 5e), we observed a much larger red-shift of the bilin band in MvirDBXN (from 642 nm in unbound bilin to 679 nm in MvirDBXN) compared with that in MperDBXN (to 663 nm) and especially in TcanDBXN (to 660 nm) (Fig. 5d). In all cases, due to protein-induced co-planarity of pyrrole rings, the bound bilins demonstrate much higher absorption in the Q region (600-700 nm) than in the Soret region (300-400 nm) compared to unbound bilin in its relaxed conformation (Fig. 5d).

Notably, the planar conformation of the unique conjugated bilin of MvirDBXN is stabilized by self-interaction of the carboxy group of A ring cysteinyl with the nitrogen atoms of B and C rings via short H-bonds (Fig. 5e). This flat bilin conformation is imposed by the tight binding pocket of MvirDBXN located outside of the lipid-binding cavity (Fig. 6a). This pocket is formed between the β-sheet of the LBD and the α-helices of the AHD. It is shielded by the well-resolved N655 glycan likely acting as a lid held in place by a developed network of H-bonds between the glycan moieties and the bilin or residues coordinating it (Fig. 6b). Notably, deglycosylation did not alter the spectral properties of the protein, indicating that this glycan is dispensable for keeping the bilin bound. Indeed, bilin is stabilized by multiple chemical contacts on its own, including a salt bridge of the D ring’s propionate to R737 side chain, π-stacking interactions by which D ring is sandwiched between W571 and Y717 side chains and C ring -between W578 and Y216 side chains, and network of H-bonds between the bilin’s cysteinyls and the side chains of N575, K541, Y486 on one side and Q656, D653 on the opposite side (Fig. 6a).

**Fig. 6.**
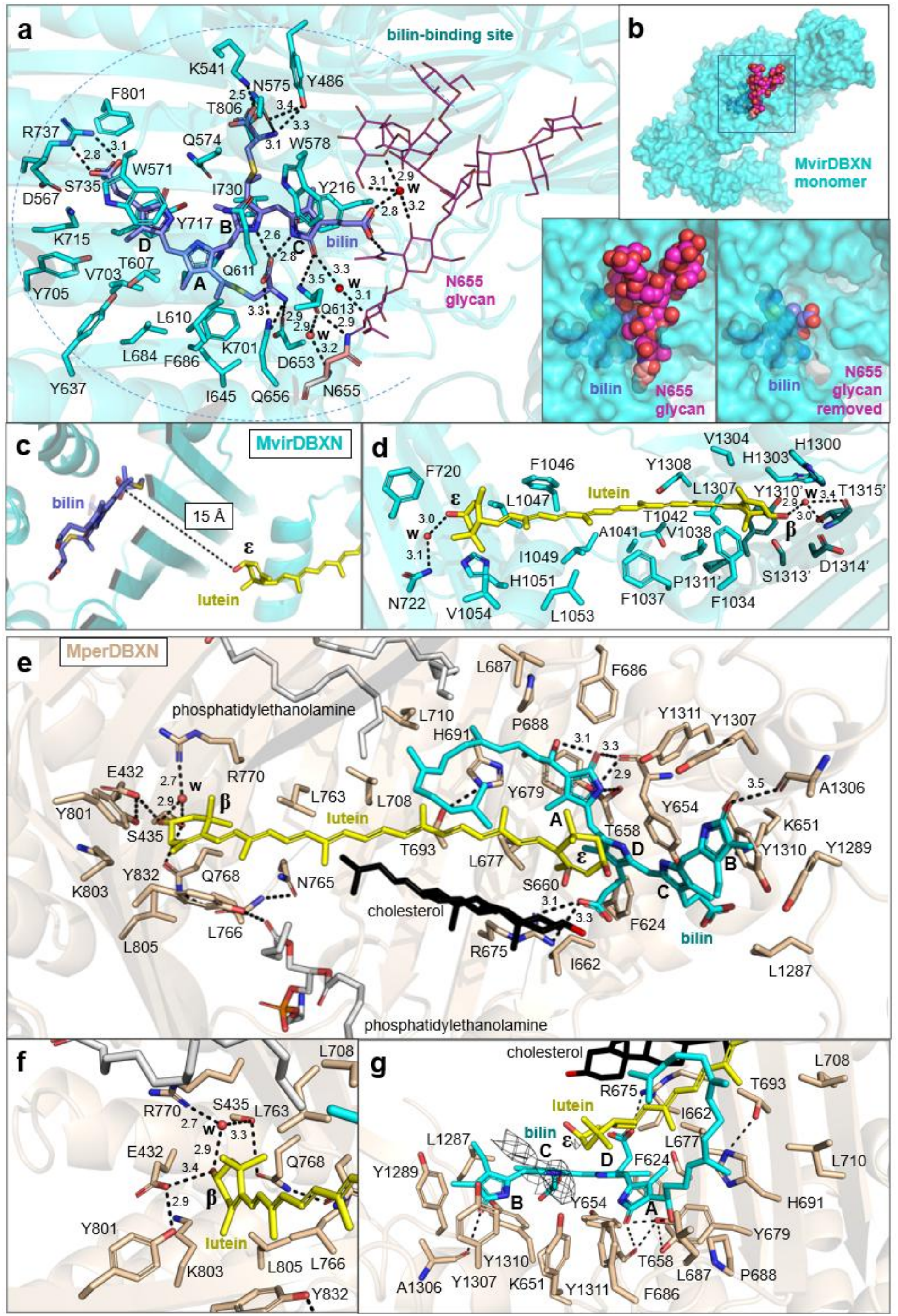
Chromophore-binding sites in dibilinoxanthinins. **a-d**, Chromophore sites in MvirDBXN. **a**, Residues forming the bilin-binding site in MvirDBXN (outlined by thin dashed line). Bilin is shown by violet sticks (heteroatom coloring), with pyrrole rings labeled D-A-B-C. The glycan attached to N655 is shown by thin magenta sticks (the N655 side chain is salmon). Key water molecules are shown by small red spheres and labeled **w**, lutein rings are labeled β and ε, polar contacts are shown by black dashed lines with key distances indicated in Å. **b**, Location of the bilin-binding site in MvirDBXN monomer (surface representation) covered by the N655 glycan (magenta spheres, heteroatom coloring). Closeup views of the tentative entry to the bilin-binding site, with the covering glycan present or removed, as indicated. **c**, Mutual orientation of lutein and bilin in their sites within MvirDBXN, separated by 15 Å. Lutein is bound in the lipid-binding cavity, bilin is bound in its peculiar binding site separated from the lipid-binding cavity by the β-sheet. **d**, Lutein-binding site in MvirDBXN. Side chains of the amino acid residues belonging to the second protein subunit and contributing to the lutein-binding site are colored by dark emerald. **e-g**, Chromophore sites in the MperDBXN lipid-binding cavity (lutein is yellow, bilin is cyan, both shown by sticks with heteroatom coloring). Bilin pyrrole rings are labeled B-C-D-A, lutein rings are labeled β and ε. Some lipid atoms (grey sticks, heteroatom coloring) are removed for clarity. **f**, Closeup view of the region coordinating the β-ring of lutein. **g**, Closeup view of the bilin-binding site. Black mesh shows the unassigned density fragment (3.5σ) at a potential H-bonding distance to the ε-ring hydroxyl and bilin nitrogens. For both DBXNs, residues with atoms within 5 Å of chromophore atoms are shown by sticks. A full list of such residues for both proteins is found in Supplementary Table 2.

The lutein molecule in MvirDBXN is physically separated from the bilin by the β-sheet wall of the internal lipid-binding cavity, sitting at least 15 Å apart (Fig. 6c). Lutein lies in a hydrophobic groove formed by the side-chains of L1047, F1046, I1049, A1041, V1038, L1307, Y1308, F1037, V1304,

F1034 of one MvirDBXN subunit and Y1310’ of another subunit, and is anchored by capping water-mediated H-bonds from the ε-ring hydroxy group to N722 on one subunit and from β-ring hydroxyl to T1315’ of the opposite subunit (Fig. 6d). Not only these two-sided anchors likely drive the protein’s observed chemical selectivity for lutein over the monohydroxylated alternative, β-cryptoxanthin (Supplementary Fig. 9), but they also additionally stabilize the MvirDBXN dimer.

By contrast, the bilin and lutein molecules in MperDBXN are clustered in close proximity within the inner cavity (Fig. 6e). They are anchored by multiple H-bonds: the β-ring of lutein H-bonds to the E432 side-chain and makes a water-mediated interaction with R770 and S435 (Fig. 6f), while the A ring of bilin contacts the Y654 main chain carbonyl, the B ring contacts the A1306 main chain carbonyl and D ring’s propionate makes a salt bridge with the R675 side chain (Fig. 6g). In addition, the bilin’s farnesyl tail covers the lutein polyene and the A and D bilin’s rings π-stacks against the Y679 and Y654 side chains, respectively (Fig. 6e,g). The ε-ring of lutein lies almost parallel to the bilin’s D ring at a potential H-bonding distance to a continuous fragment of unassigned density (Fig. 6g).

Crucially, the unique bilin-binding pocket of MvirDBXN is entirely collapsed in MperDBXN due to localized differences in the relative orientation of the AHD and LBD secondary structures, rendering it unable to accommodate bulky ligands. Neither the lutein-binding helix-loop-helix element of MvirDBXN nor the exact chromophore-binding sites found within the MvirDBXN cavity are structurally conserved in their respective counter-species (Supplementary Fig. 10). Together with distinct chemical environments of the chromophores outlined above, this hints to the independent evolutionary history of the two Vg-like proteins conferring green pigmentation and separate neofunctionalization events leading to the emergence of spider and insect DBXNs.

## METHODS

### Animal collection

Adult and juvenile specimens of *Micrommata virescens* and several Noctuidae caterpillars have been collected during the summer and the beginning of autumn 2025 and 2026 in the vicinity of the Zvenigorod Biological Station of the Lomonosov Moscow State University (55.698679 N, 36.708973 E and 55.663328 N, 36.637040 E). Arthropod species were determined by professional entomologists prior to all upcoming procedures, additional molecular barcoding was performed for Noctuidae specimens. Spiders and caterpillars were euthanized by flash-freezing and stored at -20 °C until needed. For RNA and DNA extraction, spiders were euthanized by flash freezing in liquid nitrogen, dissected and used for nucleic acid extraction immediately.

For the analysis of the role of dietary carotenoids, one green juvenile spider was housed for two weeks in a spacious plastic container (10×15×20 cm) and fed on carotenoid-free *Lucilia sericata* larvae purchased in a local fishing store. The spider was euthanized by flash freezing and used for protein extraction immediately. *Manduca sexta* hornworms for bilin purification were purchased in a local petshop.

### Preparative protein purification

Frozen *Micrommata virescens* spiders (0.28 g) were grinded in a mortar with a pestle until homogeneity in a tenfold volume of SEC buffer (150 mM NaCl, 30 mM Tris-HCl, pH 7.6, 3 mM βME, 3 mM NaN_3_, 0.2 mM PMSF). Homogenate was centrifuged for 10 min at 21,000 × *g* at 4 °C. Supernatant was subjected to ammonium sulfate (AS) fractionation. To remove bulk proteins, 0.225 g of AS powder was added per 1 mL of supernatant under constant stirring on ice. This mixture was centrifuged for 10 min at 21,000 × *g* at 4 °C, grey pellet 1 was removed, while green supernatant 1 was salted out with another 0.166 g of AS powder added per 1 mL of the green supernatant 1. The mixture was centrifuged, light brown supernatant 2 was removed while green pellet 2 was redissolved in a minimal SEC buffer volume and clarified for 30 min at 21,000 × *g* at 4 °C. Supernatant was loaded onto a Superdex 200 Increase 10/300 column (Cytiva) pre-equilibrated with SEC buffer for fine purification by SEC at a 0.8 mL min^-1^ flow rate (5 mL loop). Elution of the green protein was followed by 460 nm absorbance using a ProStar335 diode-array detector (Varian, Australia). Green-colored fractions were analyzed by SDS-PAGE in 15% gel using band imaging on GelDoc EZ (Bio-Rad). Fractions corresponding to the elution volume of 12-15.2 mL, found to be the most intensely colored, were pooled and concentrated using a centrifuge concentrator. For acidic precipitation of contaminant proteins, pooled fractions were dissolved in a 6-fold volume of Buffer A for cation-exchange chromatography (20 mM NaCl, 20 mM sodium acetate, pH 4.5), incubated on ice for 15 minutes and then centrifuged for 30 min at 15,557 × *g*. Slightly greenish pellet was removed, while green supernatant was buffer-exchanged to Buffer A with a centrifuge concentrator and clarified by centrifugation again.

Supernatant was loaded onto an UnoS6 column pre-equilibrated with Buffer A and eluted with a linear gradient (0-20 min 0% Buffer B, 20-77 min 10-70% Buffer B, 77-80 min 100% Buffer B 1.5 mL min^-1^ flow rate) using Buffer B (1 M NaCl, 20 mM sodium acetate, pH 4.5). Elution of the green protein was followed by 460 nm absorbance by a ProStar335 diode-array detector (Varian, Australia). Green-colored fractions were analyzed by SDS-PAGE using band imaging on GelDoc EZ (Bio-Rad). Fractions corresponding to the elution time of 60-72 min were found to be the most pure and were then pooled, concentrated and buffer-exchanged into SEC buffer.

The same protocol was used for MperDBXN isolation. Protein was purified by consequent AS precipitation, SEC and cation-exchange chromatography on UnoS6 with minimal deviations.

### Analytical SEC

The presence of DBXN-like protein with bilin and xanthophyll absorption was screened using analytical SEC with diode-array detection. To this end, the species collected in small numbers were used directly by grinding in a mortar with a pestle until homogeneity in a minimal volume of SEC buffer. Homogenate was then transferred to a centrifuge tube and centrifuged 30 min at 21,400 × *g* at 4 °C, then supernatant was transferred to a clean tube and centrifuged again in the same manner. The final supernatant was loaded onto a Superdex 200 Increase 5/150 column (Cytiva) pre-equilibrated with SEC buffer (150 mM NaCl, 30 mM Tris-HCl, pH 7.6, 3 mM βME, 3 mM NaN_3_, 0.2 mM PMSF), filtered through 0.22 μm filter and degassed. The flow rate was 0.45 mL min^-1^. For pumping and spectrum detection, a ProStar 210/335 HPLC system (Varian, Australia) was used, with detection in the 240-850 nm range (1 nm step), and 2.5 Hz data collection frequency. The caterpillar hemolymph samples were first clarified by centrifugation and then injected directly onto a Superdex 200 Increase 5/150 column (Cytiva) run at a 0.45 mL min^-1^ flow rate. The absorbance spectra corresponding to the SEC peak maxima were compared.

Additionally, we used SEC to analyze the oligomerization of purified MvirDBXN and MperDBXN samples, and TcanDBXN purified earlier ^22^ was used for reference. In addition, to study concentration-dependent behavior, we applied dilution series for the purified proteins as well as the intact caterpillar hemolymph. The hemolymph was extracted by direct pipetting from the cut cuticle and then clarified by centrifugation for 10 min at 21,400 × *g* at 4 °C before loading on SEC. Strong bilin absorbance at 660 nm precluded us from using SEC coupled to multiangle light scattering (SEC-MALS), a gold standard method used to determine absolute molar mass and oligomeric states of proteins, because of the measuring laser at this specific wavelength. Thus, we had to use SEC columns calibrated with protein standards: bovine serum albumin (66 kDa monomer, 132 kDa dimer), α-lactalbumin (15 kDa monomer, 29 kDa dimer) and neutral-alkaline invertase 1 from *Arabidopsis thaliana* (377 kDa hexamer, 754 kDa dodecamer).

Absorbance spectra of MvirDBXN, TcanDBXN and MperDXBN were retrieved from the diode array data recorded during the SEC runs with the help of an Agilent 1260 Infinity II Diode Array Detector WR (G7115A) spectrally calibrated using built-in holmium oxide filter according to manufacturer’s instructions. Absorbance spectrum of BmCBP complexed with lutein was obtained likewise. Absorbance spectrum of pure lutein in 100% acetone was recorded using NP80 Nanophotometer (Implen, Germany) and was used for reference.

### Estimation of DBXN concentration in hemolymph

A flash-frozen *Melanchra persicariae* specimen was defrosted, dried off with a paper towel and then cuticle on the dorsal side was gently cut by eye scissors. Oozing hemolymph was quickly collected with a pipette, moved to a plastic tube, purged with nitrogen gas to prevent melanization and centrifuged for 10 min at 21,400 × *g*. The supernatant obtained was used for recording absorbance spectrum on a NP80 nanophotometer (Implen, Germany). Purified MperDBXN was concentrated with a centrifuge concentrator to reach the same absorption at 470 nm and 660 nm, thereby matching DBXN concentration in the hemolymph. The concentrated solution of purified MperDBXN thus obtained was used for the concentration measurement by spectrophotometry using the calculated extinction coefficient at 280 nm of 1.18 mg/mL^-1^ cm^-1^, (10.61 mg mL^-1^) by in-gel densitometry using ImageLab (GelDoc EZ, BioRad) (7.6 mg/mL) and by the standard Bradford protein assay (CLARIOstar, BMG Labtech) (8 mg mL^-1^). The average value (9 mg mL^-1^) was used.

### Native-PAGE

To assess the oligomeric state of MvirDBXN and MperDBXN, purified proteins at native concentration (∼20 mg mL^-1^ and ∼8 mg mL^-1^, respectively) were loaded (∼2 μg per sample) on native PAGE in 80 mM Tris-glycine, pH 8.6, in gradient separating 6-15% acrylamide gel (5% acrylamide concentrating gel) and run in Mini-PROTEAN Tetra system (BioRad) in 1 mm glass for 2 h (restricted at 10 mA current for the first 10 min and then at 250 V voltage for the rest of the run). While the MvirDBXN sample analyzed was stored at 4 °C, the MperDBXN sample underwent thawing after long storage at -80 °C, which may have induced additional dimeric instability. Bovine serum albumin and *Arabidopsis thaliana* CINV1 invertase were used as *M*_w_ calibrants. Invertase samples were kindly provided by Ilya A. Sedlov. The results were visualized by Coomassie brilliant blue G250 staining.

### Analysis of DBXN glycosylation

To assess MvirDBXN and MperDBXN N-glycosylation, an aliquot of purified protein was dissolved in SEC Buffer (5 μL, A_280_=1) and 1 μL of PNGase F (0.5 mg mL^-1^) ^22^ was added. The mixture was incubated for 30 min at 30 °C and resolved on 8% SDS-PAGE (for MvirDBXN) or 15% SDS-PAGE (for MperDBXN). Untreated protein was used as a control.

### MALDI mass spectrometry and identification of proteins

Protein bands (PNGase F-treated and untreated MvirDBXN band samples as well as untreated MperDBXN band samples) from Coomassie brilliant-blue G250 stained gel were excised, gel slices were ground in a tube and then incubated in a trypsin solution (MS grade) for 3 h at 37 °C. After centrifugation, 1.5 μL of supernatant were loaded onto a MALDI target plate and mixed with 1 μL of saturated dihydroxybenzoic acid (DHB) in 50% acetonitrile in water, additionally containing 0.5% TFA and dried at room temperature. Analysis was carried out in both reflected mode and tandem mode to obtain fragmentation spectra. Measurements were performed on a UltrafleXtreme MALDI-TOF mass spectrometer (Bruker, Germany), equipped with a Nd:Yag laser (355 nm), detecting positively charged ions with the following settings: detection range 500-6500 *m/z*, voltage on IS1 -20kV, IS2 -17.7 kV, lens -7.7 kV, reflector 1 -21.2 kV, reflector 2 -10.8 kV. Data processing was carried out using Compass FlexAnalysis 3.3 software (Bruker Daltonik, Germany).

Search of glycosylated peptides was performed by pairwise comparison of MS spectra acquired for PNGase F treated and untreated MvirDBXN samples. Peptide fragmentation spectra were used for *de novo* peptide sequencing. The amino acid sequences inferred from the MS spectra of the MvirDBXN sample were used individually for search against the *Micrommata virescens* transcriptome data obtained in this work. The MvirDBXN transcript was identified mostly in the abdomen BioSample.

For MperDBXN, we occasionally observed spontaneous proteolytic cleavage of the two main protein fragments resulting from in vivo convertase processing further into four bands. Such fragmented but structurally folded protein sample was subjected to MALDI MS analysis. The amino acid sequences inferred from the MS spectra of the MperDBXN sample were used individually for blastp search against the Refseq_protein database with the restriction by organism (Noctuidae, taxid:7100). The closest found homologous protein (XP_047037413.1) was used for tblastn search against unannotated *Melanchra persicariae* genome (GCA_947386135.1). Obtained protein coding regions (Ch 26, OX376669.1, reverse strand, 3615342-3609539) were assembled to the MperDBXN protein sequence in accordance with peptide MS spectra and structural data.

MALDI MS spectra for MvirDBXN (both bands from SDS-PAGE, treated and untreated with PNGase F) and MperDBXN (SDS-PAGE bands of uncleaved protein and spontaneously digested fragments) have been deposited to PRIDE under accession numbers PXD085221 and PXD085260, respectively.

### Carotenoid extraction and identification

Carotenoids were extracted from the purified protein samples or animal body homogenates with acetone, an acetone extract was then mixed with water and hexane (1:1:1 by volume) for phase separation. The upper fraction was moved to a clean tube, dried under nitrogen gas, redissolved in acetone and loaded onto a Nucleosil C18 4.6/250 column (MetaChem Technologies). Elution was carried out by the optimized gradient described previously ^22,44^. Collected fractions from major peaks were dried under nitrogen gas again, redissolved in methanol and subjected to LC-MS.

### Bilin extraction and identification

Bilin pigments were extracted from the protein pellets, remaining after carotenoid extraction with acetone. To this end, pellet was resuspended in methanol containing additionally 1% TFA and centrifuged. Supernatant was dried under nitrogen gas, redissolved in methanol and applied to a Waters Symmetry300 C18 5 μm 3.9×150 mm column and eluted with a linear gradient: 40% solution B to 100% 0-25 min, 100% B 25-35 min, 40% B 35-40 min. Flow rate was 0.5 mL min^-1^, solution A was 10 mM ammonium acetate in water, solution B was 10 mM ammonium acetate in 90% methanol/water. Collected fractions from major peaks were dried under nitrogen gas again, redissolved in methanol and subjected to LC-MS. The bile pigment from larval insecticyanin (biliverdin IXγ) ^45^ was extracted from *Manduca sexta* hemolymph and used as a reference.

### LC-MS identification of chromophores

LC-MS/MS analysis was performed using a high-resolution quadrupole time-of-flight mass spectrometer, Impact II (Bruker Daltonik, Germany), equipped with an electrospray ionization (ESI) source operating in positive ion mode, similar to our previous study ^44^. The system was coupled to a Bruker Elute binary gradient UHPLC system. Carotenoid or bilin dried pellets (or HPLC pre-purified carotenoids) were reconstituted in 100 µL of methanol with shaking for 2 min, and the samples were maintained in glass vials at an autosampler temperature of 12 °C. The injection volume was 2 µL. Chromatographic separation was carried out on a Waters ACQUITY UPLC BEH C18 column (2.1×50 mm, 1.7 µm particle size) fitted with a BEH C18 guard column (1.7 µm particle size), maintained at 45 °C. The mobile phase consisted of solvent A (water with 0.05% formic acid) and solvent B (methanol). The gradient program was as follows for carotenoids: 0-5 min, 15-1% A; 5-8 min, 1% A; 8-8.2 min, 1-15% A; 8.2-10 min, 15% A, at a constant flow rate of 0.2 mL min^-1^. Bilins were applied with direct injection. Mass spectra were acquired over an *m/z* range of 20-1500. The ESI source parameters were: capillary voltage, 4500 V; nebulizer pressure, 3.0 bar; drying gas flow, 6 L min^-1^; drying temperature, 250 °C; and spectral acquisition rate, 3 Hz. Automated MS/MS experiments were performed with a fragmentation energy of 23-35 eV. Automatic internal calibration was conducted using a sodium formate solution. Data processing was carried out using Compass DataAnalysis 5.1 software (Bruker Daltonik, Germany).

### Cryo-EM sample preparation and data collection

Protein samples (21 mg mL^-1^ for MvirDBXN and 9 mg mL^-1^ for MperDBXN), stored and delivered at 4 °C, were diluted with SEC buffer to reach the concentration of ∼1-2 mg mL^-1^ immediately before application to grids. Quantifoil R1.2/1.3 300 mesh holey carbon copper grids were glow-discharged for 60 s at 15 mA to increase the surface hydrophilicity. Cryo-EM grids were then prepared using Vitrobot Mark IV operated at 4 °C and 100% humidity. Briefly, 4 µL samples were applied to the treated grids and then blotted for 4 s with blot force 10. The grids were then flash plunged into liquid ethane pre-cooled with liquid nitrogen. The grids were screened using Titan Krios equipped with a K2 camera. Qualified grids were then transferred to Titan Krios equipped with Gatan Bio-Quantum energy filter and K3 Summit camera for large scale data collection. The microscope was operated at 300 kV and controlled by EPU software. Micrographs were collected using super-resolution counting mode with slit width of 20 eV on the energy filter, and with nominal defocus from -1 µm to -2 µm. The magnification was set to 105,000x, corresponding to calibrated pixel size of 0.83 Å. Each micrograph stack was exposed for 1.72 s with 32 frames, resulting in a total dose of approximately 50 e^-^Å^-2^, and each frame with a dose of 1.5625 e^-^Å^-2^. Data collection statistics are summarized in Supplementary Table 1.

### Cryo-EM data processing and model building

Cryo-EM data were processed using cryoSPARC (ver. 4.4.1 and v. 5.0) ^46^. Movie pre-processing included motion correction and CTF estimation. From 5,486 and 3,348 selected micrographs, 2,787,987 and 1,165,126 particles were picked for the MvirDBXN and MperDBXN samples, respectively, and extracted into 320-pixel and 256-pixel boxes, respectively. Multiple rounds of reference-free 2D classification were performed to select optimal particle subsets. Cleaned particle sets (916,757 for MvirDBXN and 293,454 for MperDBXN) were used for *ab initio* reconstruction, homogeneous refinement, reference-based motion correction, and local refinement with a soft mask encompassing the entire complex and no symmetry imposed. This yielded maps at 2.58 Å and 2.95 Å resolution for MvirDBXN and MperDBXN, respectively. Both maps exhibited clear C2 symmetry, hence final maps were obtained through local refinement with C2 symmetry imposed. The final resolutions, estimated by the gold-standard FSC (0.143 criterion), were 2.21 Å for MvirDBXN and 2.81 Å for MperDBXN. Local resolution was estimated using Phenix (ver. 2.0) ^47^. Data processing statistics are summarized in Supplementary Table 1. AlphaFold 3 ^48^ structure predictions for MvirDBXN and MperDBXN served as initial templates and were docked into the cryo-EM maps using ChimeraX (ver. 1.9) ^49^. Models were manually adjusted and rebuilt using COOT ^50^. Ligands were built into the model in COOT. The geometry-optimized models of MvirDBXN and MperDBXN were subjected to global refinement using Phenix (ver. 2.0). The refinement statistics are summarized in Supplementary Table 1.

### *M. virescens* RNA sequencing

*M. virescens* tissue samples were homogenized in TRIzol reagent (Invitrogen, USA) using a Bioprep-24R bead mill homogenizer (Allsheng, China). Total RNA was extracted with the Monarch Total RNA Miniprep Kit (NEB, USA) according to the manufacturer’s TRIzol-based protocol. RNA integrity was evaluated on a TapeStation 4200 system (Agilent, USA) using High-Sensitivity RNA ScreenTape. RNA integrity numbers (RIN) ranged from 9.4 to 9.8.

For library preparation, 800 ng of total RNA was used for enrichment of polyadenylated RNA with the Poly(A) mRNA Magnetic Isolation Module (NEB, USA). Sequencing libraries were prepared with the MGIEasy Fast RNA Library Prep Set (MGI, China) according to the manufacturer’s instructions, with the following modifications: RNA fragmentation was performed at 87 °C for 6 min, Directional Second Strand Buffer (with dUTP) was used, and the libraries were amplified for 12 PCR cycles.

Sequencing was performed on the DNBSEQ-T7 platform (MGI, China) using a paired-end 150-bp configuration. DNA nanoballs loaded onto the flow cell were generated from circularized libraries.

## Data availability

The atomic coordinates have been deposited in the Protein Data Bank with the accession codes 27AI (MvirDBXN) and 27AJ (MperDBXN). The cryo--EM maps have been deposited in the Electron Microscopy Data Bank with accession codes EMD-81010 (MvirDBXN), EMD-81011 (MperDBXN). Transcriptome shotgun assembly data for *M. virescens* have been deposited with the National Center for Biotechnology Information under TSA accession GLNE00000000 (https://www.ncbi.nlm.nih.gov/nuccore/GLNE00000000), BioProject accession PRJNA1456509 (https://www.ncbi.nlm.nih.gov/bioproject/PRJNA1456509). Three BioSamples of *Micrommata virescens* adult female sample tissues were deposited: legs (BioSample accession SAMN57408515; https://www.ncbi.nlm.nih.gov/biosample/SAMN57408515), abdomen (BioSample accession SAMN57408516; https://www.ncbi.nlm.nih.gov/biosample/SAMN57408516) and cephalothorax (BioSample accession SAMN57408517; https://www.ncbi.nlm.nih.gov/biosample/SAMN57408517). MALDI mass spectrometry data for identification of MvirDBXN and MperDBXN sequences have been deposited with PRIDE ^51^ under accession numbers PXD085221 and PXD085260, respectively.

## Acknowledgements

The authors are thankful to Fedor A. Martynovchenko and Nikita I. Zhiganov (Entomology department, Biological Faculty, Moscow State University) for help with identification of spider species, general consultations and advice, to Ekaterina K. Zharkova (FRC of Biotechnology of RAS) for help with MALDI analysis of DBXNs species, to Dr. Maksim V. Ovcharov for help with HPLC-MS, to Prof. Alexey G. Katrukha and Prof. Alexey A. Polilov (Faculty of Biology, Lomonosov Moscow State University) for facilitating access to the Zvenigorod Biological Station, to Arseniy E. Belov and German A. Dya for photos of *M. virescens*, to Denis R. Lisitskii and Aleksandra A. Denisova for help with collection of arthropods, to Ilya A. Sedlov for *Arabidopsis thaliana* CINV1 invertase and to Maksim K. Volkov for general recommendations on gradient native gel-electrophoresis. This work was supported by the Ministry of Science and Higher Education of the Russian Federation (N.A.E., A.D.B., V.O.P., K.M.B., and N.N.S.), Guangdong Basic and Applied Basic Research Foundation (No. 2024B1515120029 to H.W.Z.), National Natural Science Foundation of China (NSFC, No. 82372269 to H.W.Z.), and Shenzhen Science and Technology Program (No. KJZD20240903102205008 to H.W.Z.). Mass spectrometry experiments were carried out on the equipment of the Core Shared Research Facility “Industrial Biotechnologies” of the Federal Research Center “Fundamentals of Biotechnology”, Russian Academy of Sciences. The cryo-EM data were collected at the Cryo-EM Center of Southern University of Science and Technology.

## Author contributions

Conceptualization: N.A.E. and N.N.S.

Methodology: N.A.E., A.D.B., G.A.M., A.A.L. and N.N.S.

Software: A.D.B., A.A.L., G.A.M., H.Z., K.M.B., and N.N.S.

Validation: N.A.E., A.D.B., K.M.B., and N.N.S.

Formal analysis: N.A.E., A.D.B., A.A.L., E.I.K., K.M.B., N.N.S.

Investigation: N.A.E., A.D.B., A.A.L., A.M.A., E.I.B., G.A.M., H.Z., and N.N.S.

Resources: G.A.M., E.I.K, H.Z., V.O.P., K.M.B., K.V.S., and N.N.S.

Data curation: A.D.B., A.A.L.

Writing-original draft: N.N.S.

Writing-review and editing: N.N.S., with input from all authors.

Visualization: N.A.E, A.A.L. and N.N.S.

Supervision: N.N.S.

Project administration: V.O.P.

Funding acquisition: N.A.E., A.D.B., H.Z., V.O.P., K.M.B., K.V.S. and N.N.S.

## SUPPLEMENTARY INFORMATION

### Supplementary Tables

**Supplementary Table 1.**
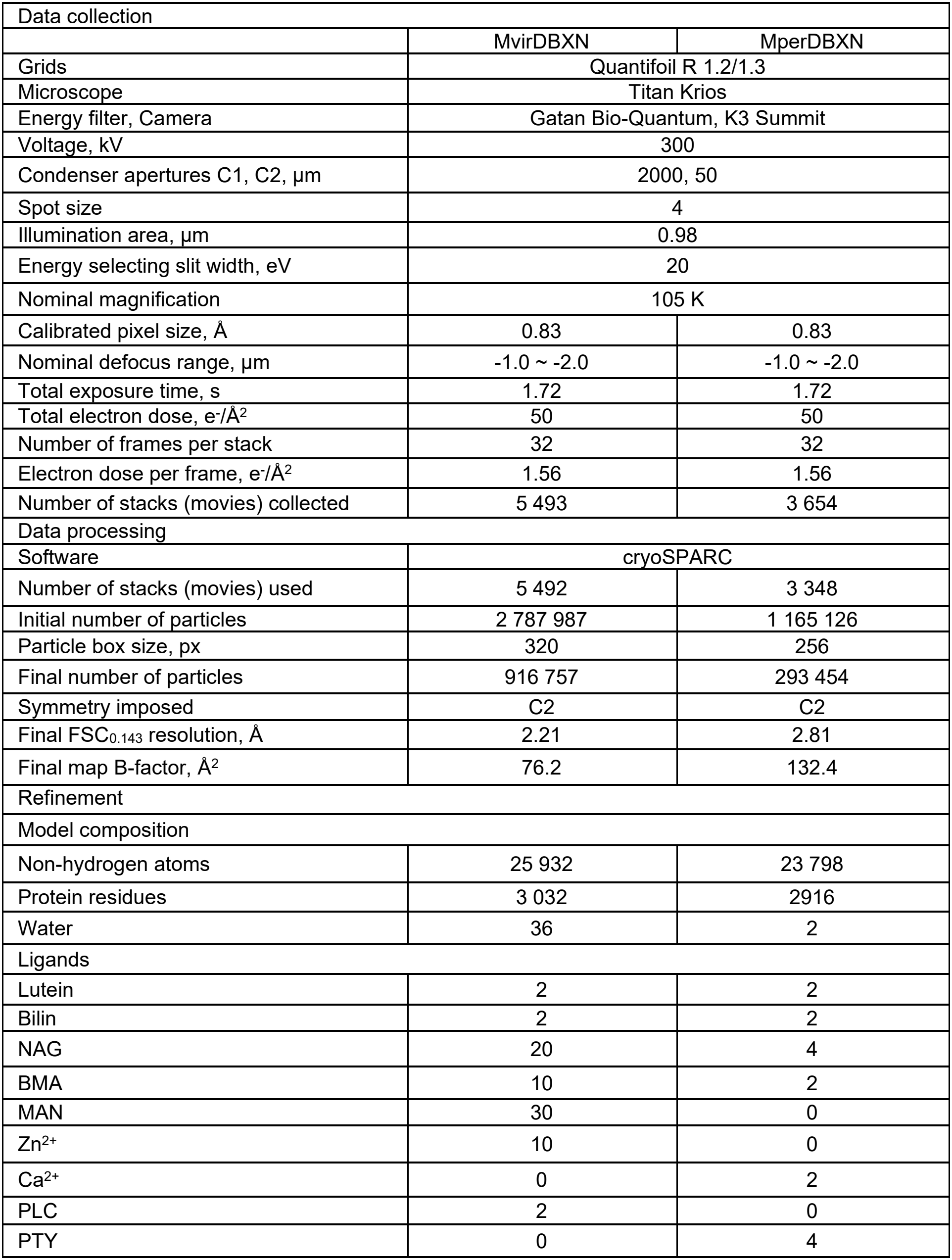
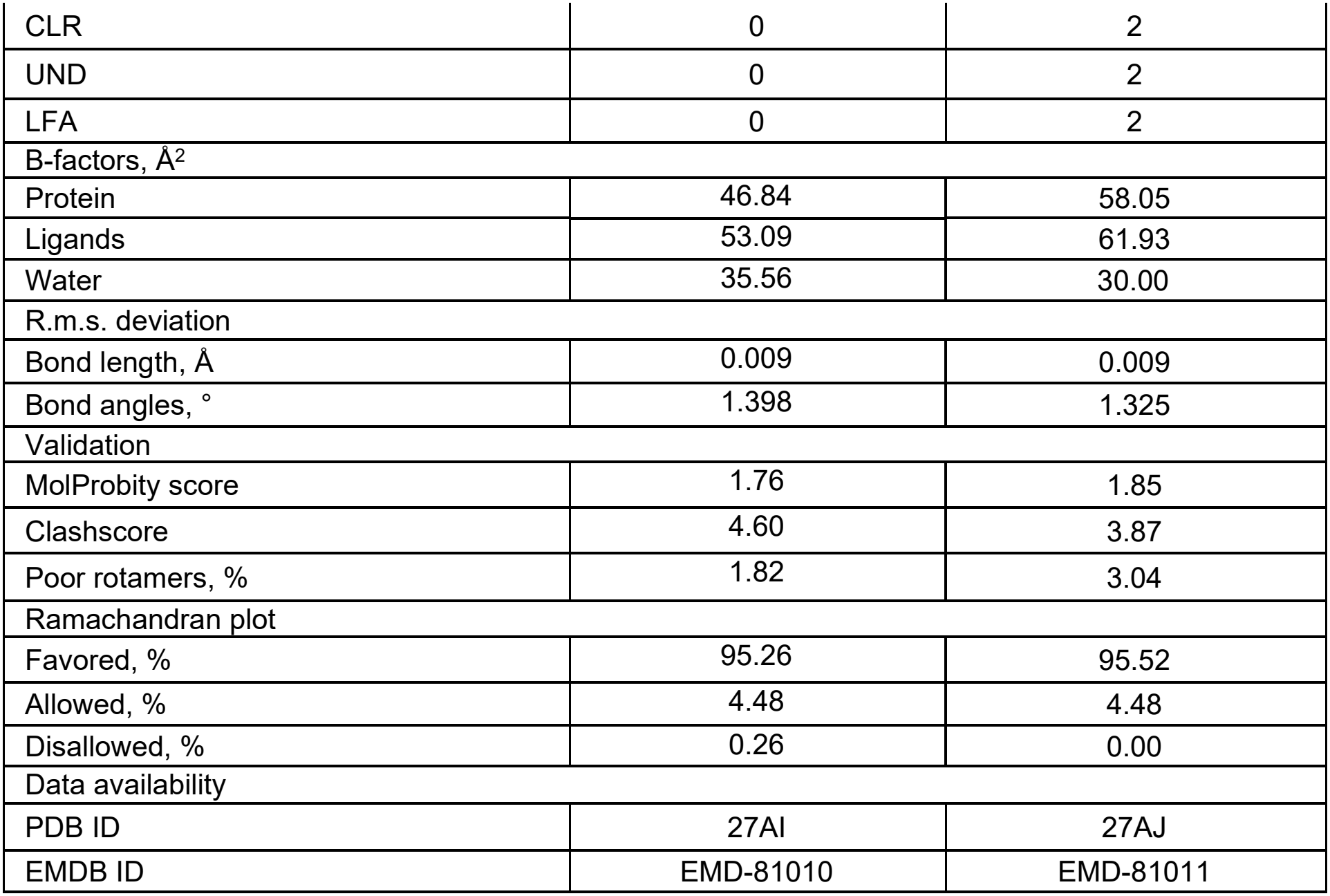
Cryo-EM data collection, processing, and model refinement statistics.

| Data collection |  |  |
|  | MvirDBXN | MperDBXN |
|---|---|---|
| Grids | Quantifoil R 1.2/1.3 |  |
| Microscope | Titan Krios |  |
| Energy filter, Camera | Gatan Bio-Quantum, K3 Summit |  |
| Voltage, kV | 300 |  |
| Condenser apertures C1, C2, µm | 2000, 50 |  |
| Spot size | 4 |  |
| Illumination area, µm | 0.98 |  |
| Energy selecting slit width, eV | 20 |  |
| Nominal magnification | 105 K |  |
| Calibrated pixel size, Å | 0.83 | 0.83 |
| Nominal defocus range, µm | -1.0 ~ -2.0 | -1.0 ~ -2.0 |
| Total exposure time, s | 1.72 | 1.72 |
| Total electron dose, e<sup>-</sup>/Å<sup>2</sup> | 50 | 50 |
| Number of frames per stack | 32 | 32 |
| Electron dose per frame, e<sup>-</sup>/Å<sup>2</sup> | 1.56 | 1.56 |
| Number of stacks (movies) collected | 5 493 | 3 654 |
| Data processing |  |  |
| Software | cryoSPARC |  |
| Number of stacks (movies) used | 5 492 | 3 348 |
| Initial number of particles | 2 787 987 | 1 165 126 |
| Particle box size, px | 320 | 256 |
| Final number of particles | 916 757 | 293 454 |
| Symmetry imposed | C2 | C2 |
| Final FSC<sub>0.143</sub> resolution, Å | 2.21 | 2.81 |
| Final map B-factor, Å<sup>2</sup> | 76.2 | 132.4 |
| Refinement |  |  |
| Model composition |  |  |
| Non-hydrogen atoms | 25 932 | 23 798 |
| Protein residues | 3 032 | 2916 |
| Water | 36 | 2 |
| Ligands |  |  |
| Lutein | 2 | 2 |
| Bilin | 2 | 2 |
| NAG | 20 | 4 |
| BMA | 10 | 2 |
| MAN | 30 | 0 |
| Zn<sup>2+</sup> | 10 | 0 |
| Ca<sup>2+</sup> | 0 | 2 |
| PLC | 2 | 0 |
| PTY | 0 | 4 |
| CLR | 0 | 2 |
| UND | 0 | 2 |
| LFA | 0 | 2 |
| B-factors, Å<sup>2</sup> |  |  |
| Protein | 46.84 | 58.05 |
| Ligands | 53.09 | 61.93 |
| Water | 35.56 | 30.00 |
| R.m.s. deviation |  |  |
| Bond length, Å | 0.009 | 0.009 |
| Bond angles, ° | 1.398 | 1.325 |
| Validation |  |  |
| MolProbity score | 1.76 | 1.85 |
| Clashscore | 4.60 | 3.87 |
| Poor rotamers, % | 1.82 | 3.04 |
| Ramachandran plot |  |  |
| Favored, % | 95.26 | 95.52 |
| Allowed, % | 4.48 | 4.48 |
| Disallowed, % | 0.26 | 0.00 |
| Data availability |  |  |
| PDB ID | 27AI | 27AJ |
| EMDB ID | EMD-81010 | EMD-81011 |

**Supplementary Table 2.** Chromophore-contacting residues.

| **MvirDBXN** |  |  | **MperDBXN** |  |  |
| **Residue** | **Type** | **Residue number** | **Residue** | **Type** | **Residue number** |
|---|---|---|---|---|---|
| H | bilin | 214 | E | lutein | 428 |
| Y | bilin | 216 | E | lutein | 432 |
| S | bilin | 217 | S | lutein | 435 |
| Y | bilin | 486 | F | bilin | 624 |
| F | bilin | 493 | K | bilin | 651 |
| K | bilin | 541 | Y | bilin | 654 |
| W | bilin | 571 | R | bilin | 655 |
| Q | bilin | 574 | T | bilin | 658 |
| N | bilin | 575 | S | bilin | 660 |
| W | bilin | 578 | I | bilin | 662 |
| T | bilin | 607 | R | both | 675 |
| L | bilin | 610 | L | both | 677 |
| Q | bilin | 611 | Y | bilin | 679 |
| Q | bilin | 613 | F | bilin | 686 |
| Y | bilin | 637 | L | bilin | 687 |
| I | bilin | 645 | P | bilin | 688 |
| C | bilin | 652 | H | both | 691 |
| D | bilin | 653 | T | both | 693 |
| Q | bilin | 656 | L | both | 708 |
| L | bilin | 684 | L | bilin | 710 |
| F | bilin | 686 | L | bilin | 761 |
| S | lutein | 699 | L | both | 763 |
| F | lutein | 700 | N | lutein | 765 |
| K | bilin | 701 | L | lutein | 766 |
| V | bilin | 703 | Q | lutein | 768 |
| Y | bilin | 705 | Q | lutein | 769 |
| K | bilin | 715 | R | lutein | 770 |
| Y | bilin | 717 | Y | lutein | 801 |
| F | lutein | 720 | K | lutein | 803 |
| N | lutein | 722 | L | lutein | 805 |
| I | bilin | 730 | Y | lutein | 832 |
| S | bilin | 735 | L | bilin | 1287 |
| R | bilin | 737 | Y | bilin | 1289 |
| F | bilin | 801 | A | bilin | 1306 |
| T | bilin | 806 | Y | bilin | 1307 |
| F | lutein | 1034 | Y | bilin | 1310 |
| F | lutein | 1037 | Y | both | 1311 |
| V | lutein | 1038 | Listed are residues with atoms located within 5 Å distance of chromophore atoms. For MperDBXN, some residues are located near both bilin and lutein atoms, which is indicated explicitly (both). |  |  |
| A | lutein | 1041 |  |  |  |
| T | lutein | 1042 |  |  |  |
| F | lutein | 1046 |  |  |  |
| L | lutein | 1047 |  |  |  |
| I | lutein | 1049 |  |  |  |
| G | lutein | 1050 |  |  |  |
| H | lutein | 1051 |  |  |  |
| L | lutein | 1053 |  |  |  |
| V | lutein | 1054 |  |  |  |
| H | lutein | 1300 |  |  |  |
| H | lutein | 1303 |  |  |  |
| V | lutein | 1304 |  |  |  |
| L | lutein | 1307 |  |  |  |
| Y | lutein | 1308 |  |  |  |
| Y | lutein | 1310 |  |  |  |
| P | lutein | 1311 |  |  |  |
| W | lutein | 1312 |  |  |  |
| S | lutein | 1313 |  |  |  |
| D | lutein | 1314 |  |  |  |

### Supplementary figures

**Supplementary Fig. 1.**
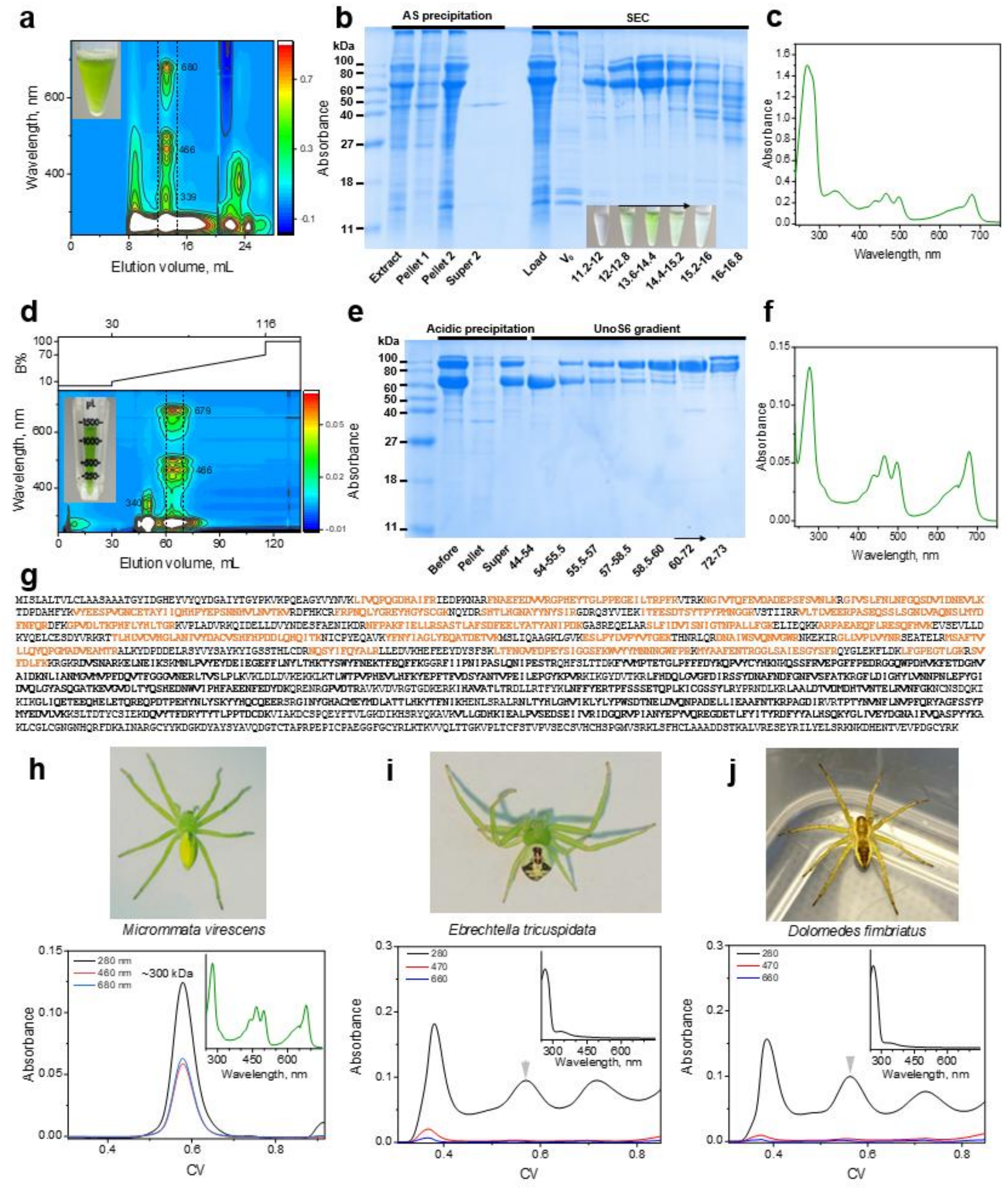
Spider dibilinoxanthinin. **a**. Spectrochromatogram obtained during size-exclusion chromatography of the soluble green pigment from *M. virescens* (MvirDBXN) on Superdex 200 Increase 10/300 (Cytiva) at 0.8 mL min^-1^. Insert shows the appearance of the loaded sample. **b**. SDS-PAGE analysis of fractions obtained during ammonium sulfate fractionation and SEC of MvirDBXN. Insert below shows the appearance of fractions collected. Those marked by the arrow were pooled and concentrated. **c**. Absorption spectrum of the semi-purified MvirDBXN preparation. **d**. Spectrochromatogram obtained during cation-exchange chromatography of semi-purified MvirDBXN after its buffer-exchange into acidic buffer (pH 4.5), performed on an UnoS6 column (Bio-Rad). The gradient structure is shown above (100% B corresponds to 1M NaCl). Insert shows MvirDBXN supernatant at pH 4.5 loaded on the column. **e**. SDS-PAGE analysis of fractions obtained upon acidification of MvirDBXN sample and cation-exchange chromatography. Fractions pooled and concentrated for cryo-EM are indicated by the arrow. **f**. Absorption spectrum of the purified MvirDBXN preparation. **g**. Mapping of MS detected peptides (bold font) on the MvirDBXN amino acid sequence. Peptides belonging to different fragments are shown by different colors. **h**. A photograph of *M. virescens* (top) and analysis of the purified MvirDBXN sample by spectrochromatography (bottom). **i,j**. Screening for the presence of DBXNs in two yellow-green spiders from the different families collected at the same spot. Each specimen photographed (top row) was used to prepare a soluble extract that was further analyzed by SEC with diode-array detection on a Superdex 200 Increase 5/150 column (Cytiva) at 0.45 mL min^-1^. SEC profiles obtained are shown below. The inserts show absorption spectra at the peak apex of MvirDBXN or at the corresponding positions of the other two profiles (as indicated by grey arrows). Apparent *M*_w_ of MvirDBXN was determined from column calibration.

**Supplementary Fig. 2.**
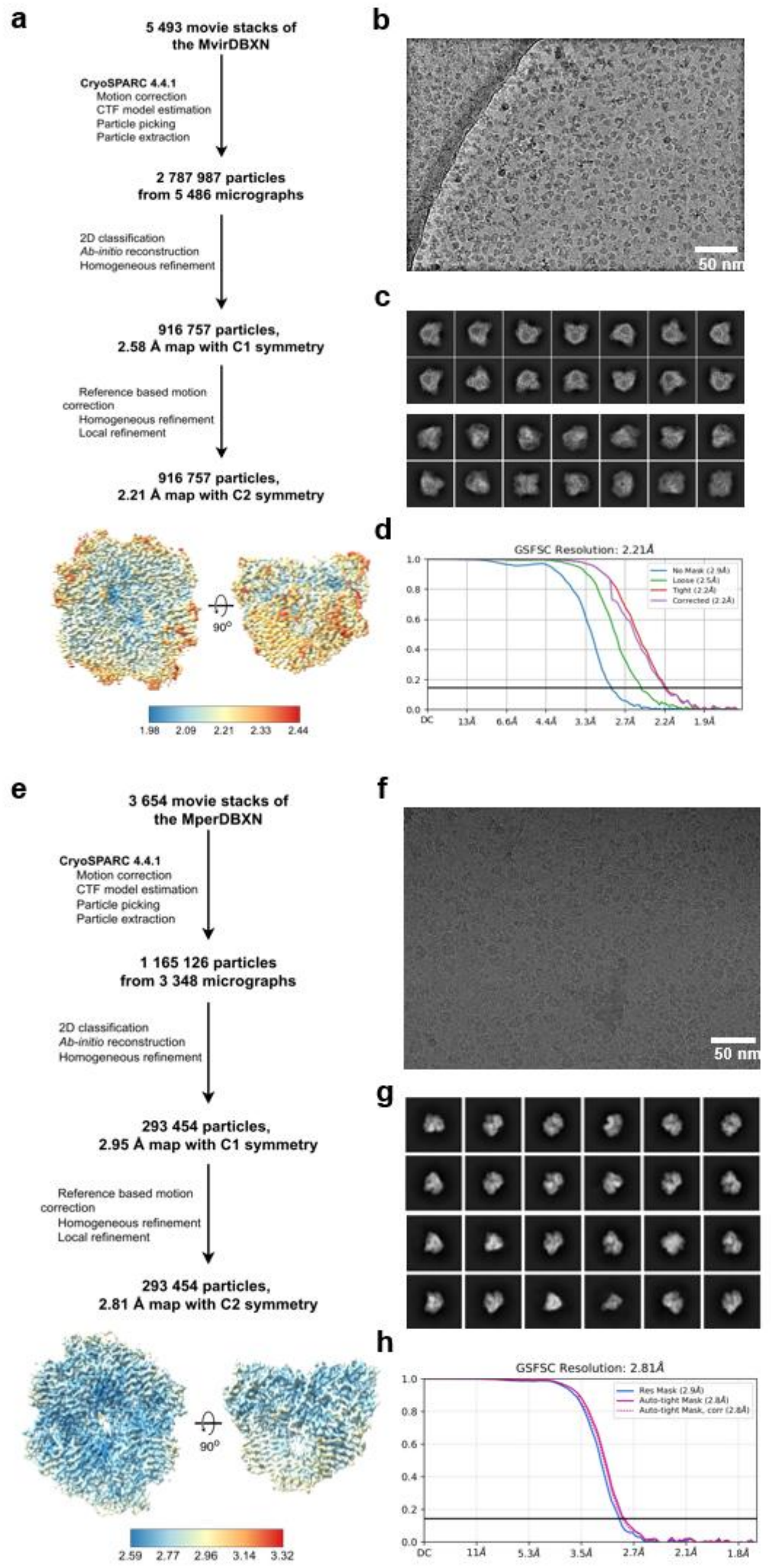
Cryo-EM data processing workflow and 3D reconstruction for MvirDBXN and MperDBXN. **a,e**. The workflow for the cryo-EM data processing. The Cryo-EM density map of MvirDBXN (**a**) and MperDBXN (**e**) is shown colored according to the local resolution calculated by Phenix (ver. 2.0) ^47^, with the color key provided in Angstroms. **b,f**. A representative motion-corrected electron micrograph of MvirDBXN (**b**) and MperDBXN (**f**). The scale bar corresponds to 50 nm. **c,g**. 2D classification of the cryo-EM data demonstrating different views of MvirDBXN (**c**) and MperDBXN (**g**). **d,h**. Estimation of the global resolution by gold-standard FSC (threshold 0.143) for MvirDBXN (**d**) and MperDBXN (**h**).

**Supplementary Fig. 3.**
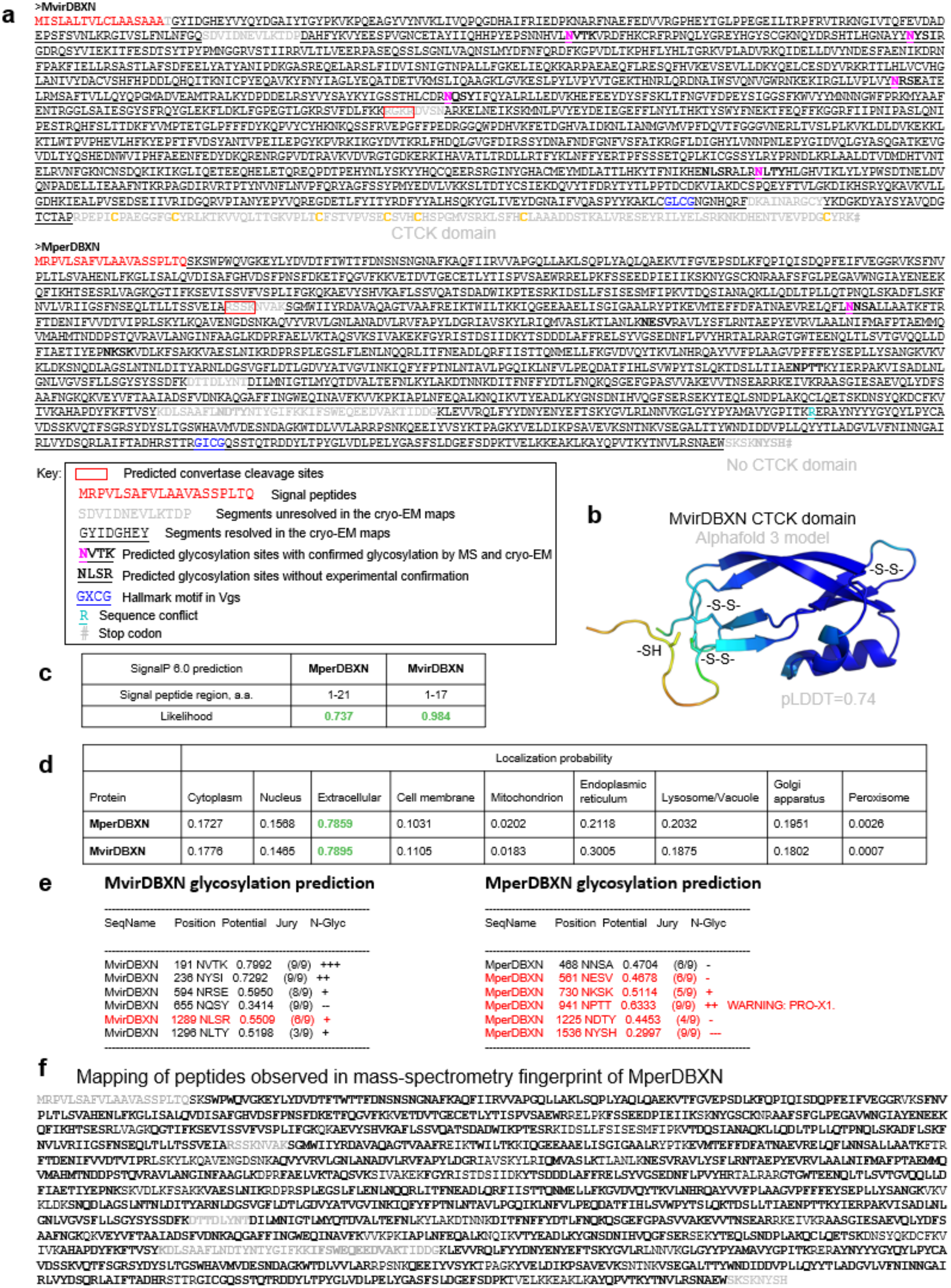
Analysis of MvirDBXN and MperDBXN sequences. **a**. Amino acid sequences of full Vg transcripts of MvirDBXN and MperDBXN with the indicated signal peptides, predicted N-glycosylation and convertase processing sites and mapping of the regions resolved in the cryo-EM structures. The key is shown below. **b**. Alphafold 3 ^48^ derived model of the predicted CTCK domain of unclear function in MvirDBXN, missing in the structure. The model is colored by pLDDT score, the average value is indicated. Three predicted disulfide bridges and one free sulfhydryl group are shown by sticks. Note that MperDBXN does not have the CTCK domain. **c**. Prediction of signal peptides in MvirDBXN and MperDBXN by SignalP 6.0 ^54^. **d**. Prediction of the localization of studied DBXNs by DeepLoc 2.0 ^55^. **e**. Prediction of N-glycosylation sites in studied DBXNs by NetNGlyc 1.0 in the standard output format ^56^. The red font indicates sites that were not experimentally observed to be N-glycosylated in studied DBXNs. **f**. Identification of MperDBXN sequence by MALDI TOF peptide fingerprint. Black font corresponds to segments modeled in the cryo-EM structure, grey font corresponds to structurally unresolved regions. Bold black font corresponds to peptide segments covered by mass spectrometry.

**Supplementary Fig. 4.**
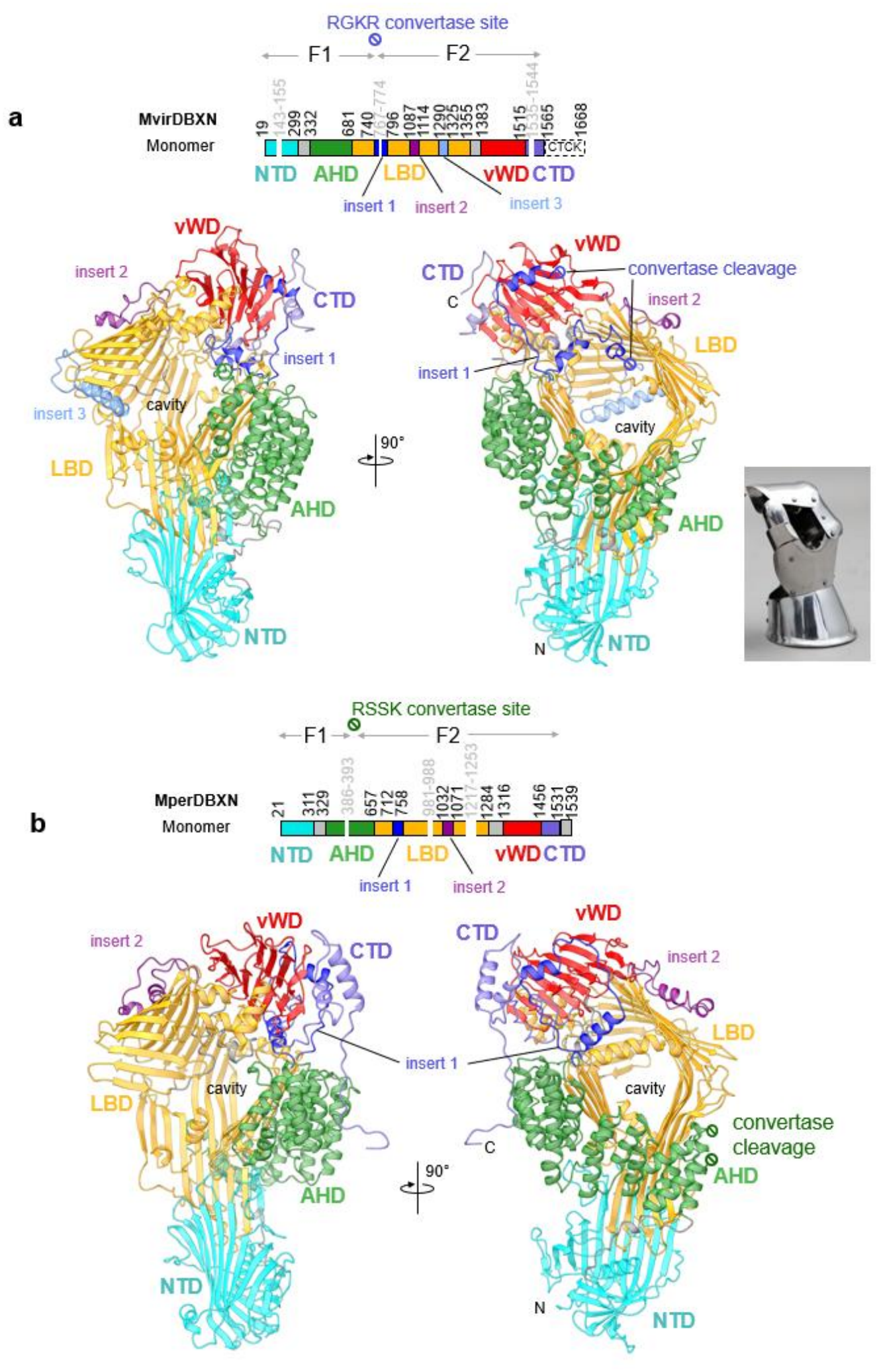
Domain structure of MvirDBXN and MperDBXN. **a**. Schematic showing sequential representation of the domains and features in MvirDBXN on top and ribbon diagram of MvirDBXN subunit with the same color coding below. Tentative convertase cleavage site and produced fragments F1 and F2 are indicated. A picture of a steel gauntlet is shown in the bottom right corner for shape analogy. The CTCK domain (dashed rectangle) of MvirDBXN is not seen in the structure. **b**. Schematic showing sequential representation of the domains and features in MperDBXN on top and ribbon diagram of MperDBXN subunit with the same color coding below. Tentative convertase cleavage site and produced fragments F1 and F2 are indicated. The CTCK domain is entirely missing in MperDBXN.

**Supplementary Fig. 5.**
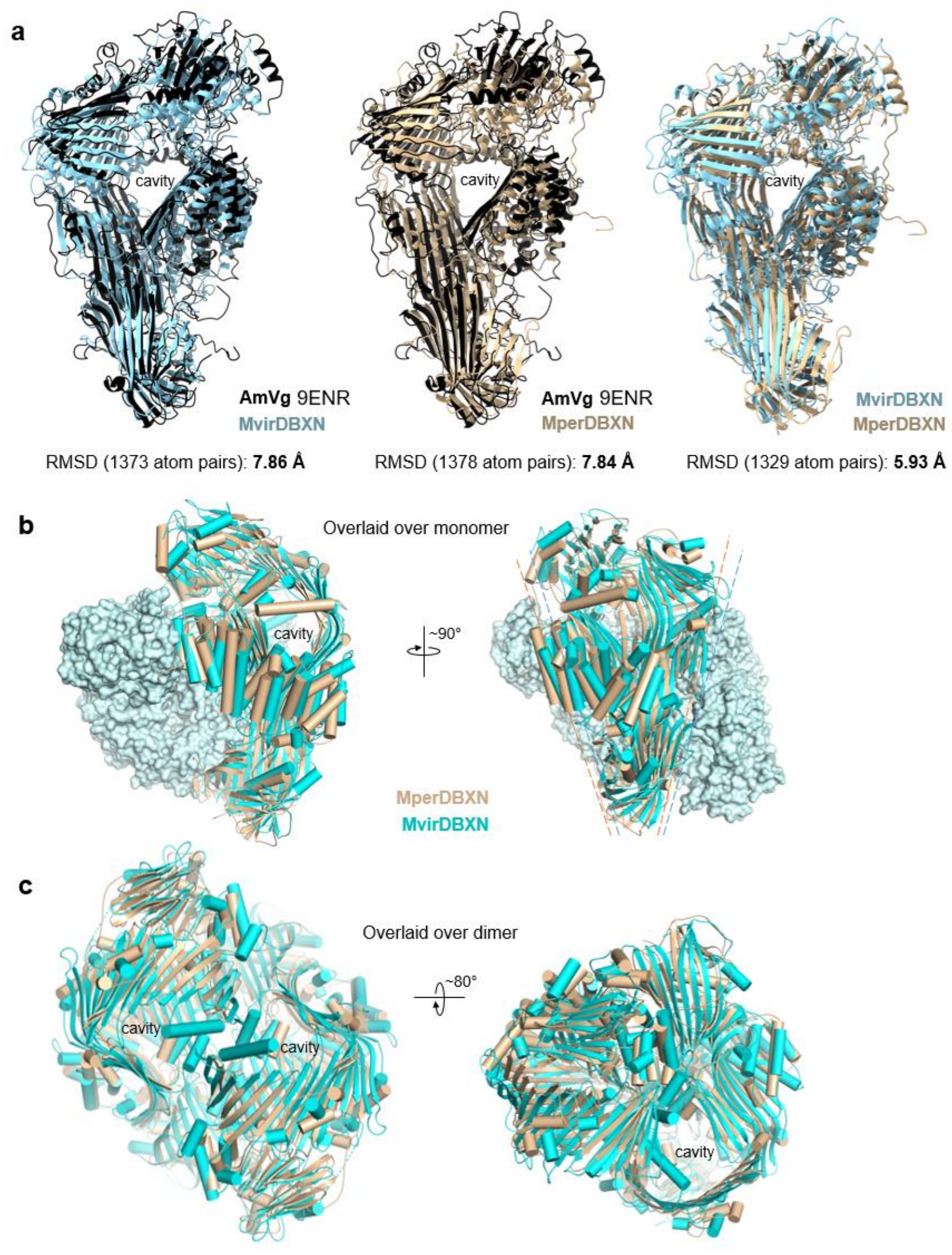
Structural comparison of MvirDBXN, MperDBXN and AmVg. **a**. Superposition of monomers as indicated. Monomeric AmVg structure (PDB 9ENR ^18^) was used for reference. Note that MvirDBXN and AmVg contain the CTCK domain lacking in MperDBXN, although this domain is not observed in any structure. Superposition of MvirDBXN and MperDBXN dimers over monomer represented by cyan surface from two nearly orthogonal views (**b**) or over dimer from two indicated views (**c**). Lipid-binding cavities are indicated. Dashed lines demonstrate a shifted position of the second subunit in MvirDBXN relative to MperDBXN within a dimer on panel b.

**Supplementary Fig. 6.**
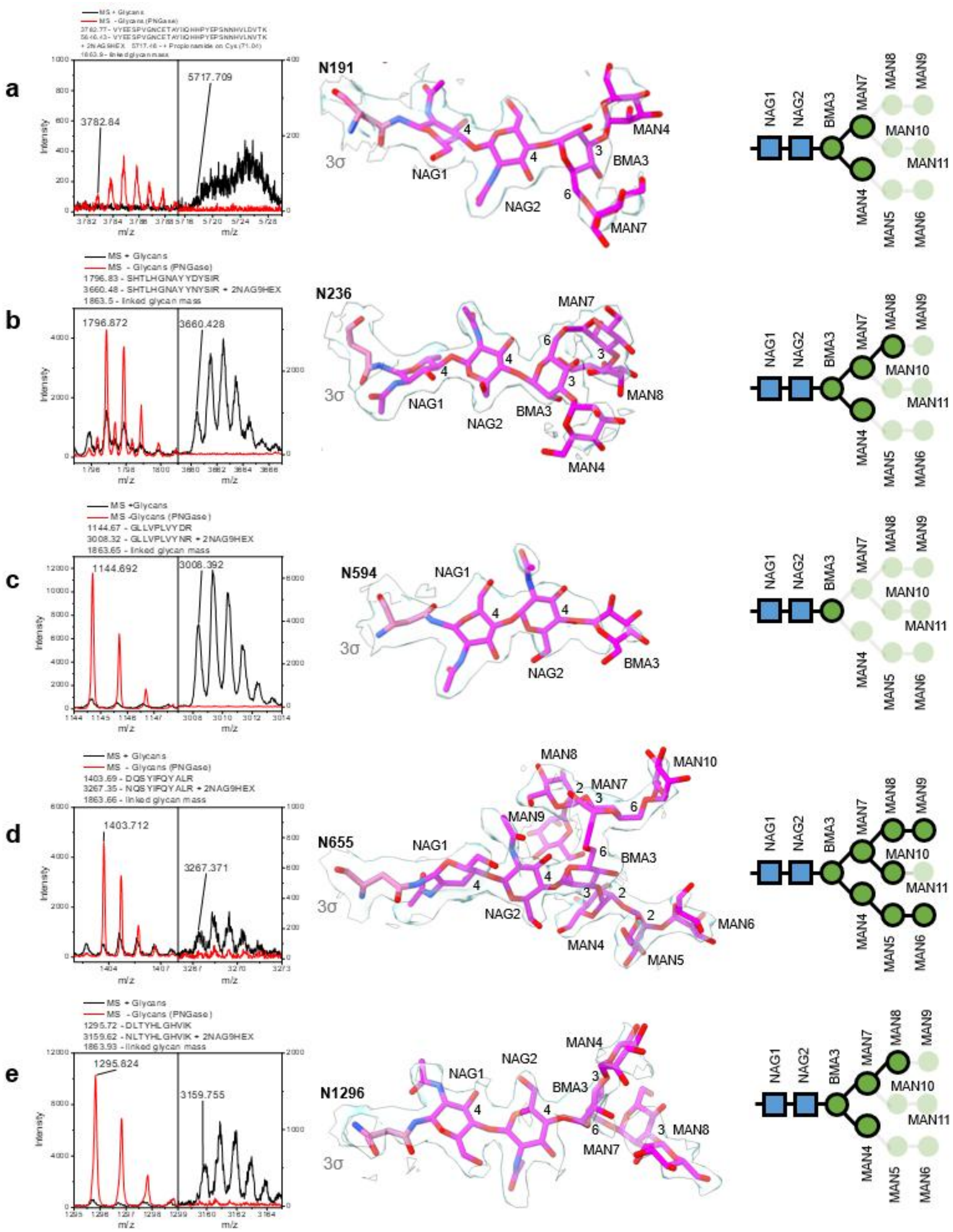
Branched N-glycans of MvirDBXN. MS spectra for the glycan-containing peptides before (black line) and after PNGase F treatment for deglycosylation (red line) (left column), glycan structure revealed by cryo-EM density maps (middle column) and schematics showing how many sugar moieties are resolved in the cryo-EM structure (right column). Carbon atoms to which downstream sugar moieties are attached are numbered. The same types of data are presented for N191 (**a**), N236 (**b**), N594 (**c**), N655 (**d**) and N1296 (**e**). N-acetylglucosamine (NAG) and mannose (BMA or MAN) moieties are labeled and numbered. Contour levels for cryo-EM maps are indicated.

**Supplementary Fig. 7.**
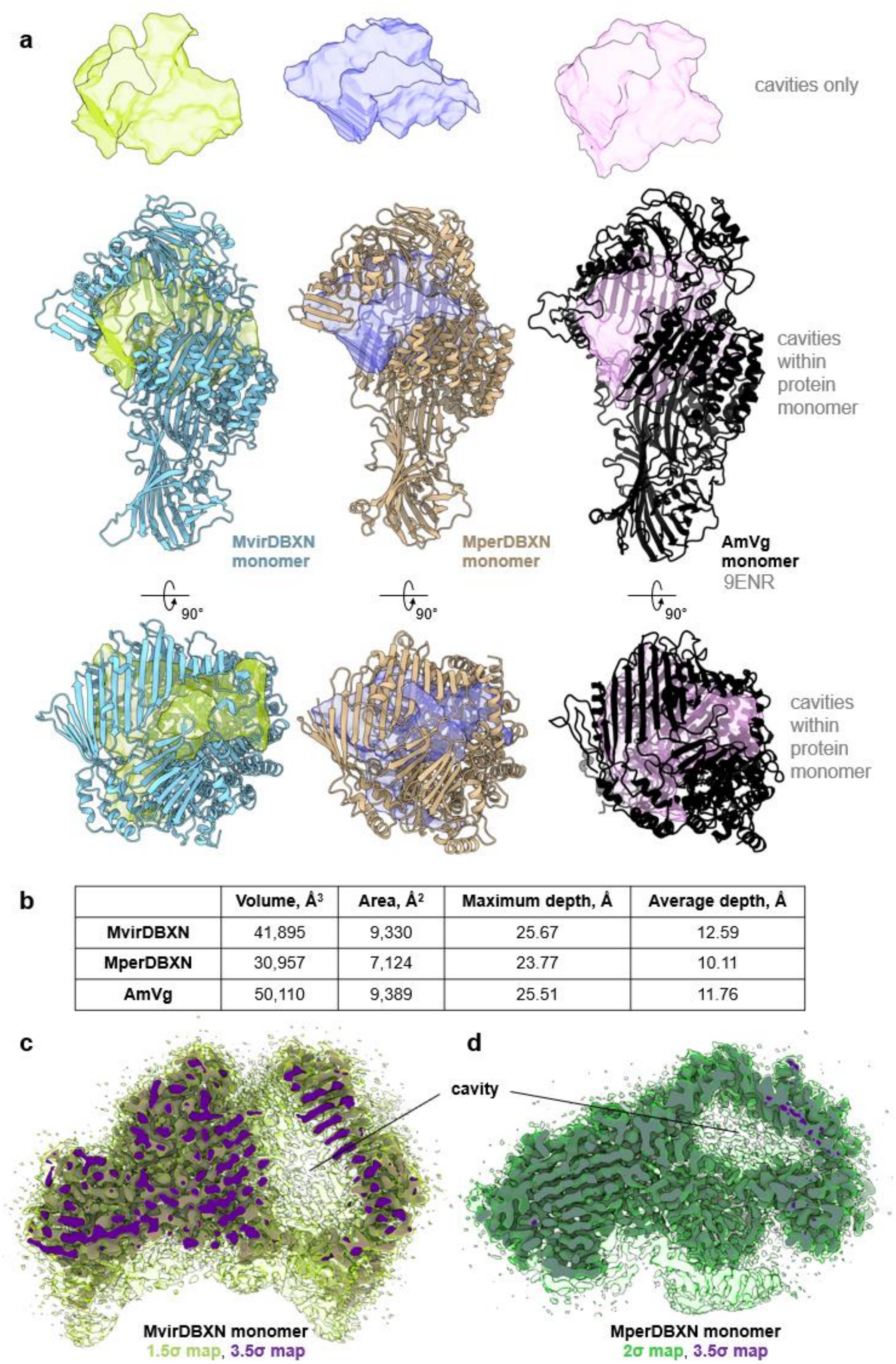
Lipid-binding cavities in MvirDBXN, MperDBXN and AmVg monomers. **a**. Depiction of cavities detected in the protein subunits shown alone, or in context of a given protein (ribbon diagrams), shown in two orthogonal views for each protein. **b**. Parameters of the cavities calculated using the pyKVFinder plug-in for ChimeraX ^57^ and the following settings for each structure as input: grid spacing 1.0 Å, inner probe radius 3.0 Å, outer probe radius 20.0 Å, exterior trim distance 2.4 Å, minimum cavity volume 999 Å^3^. The parameters were optimized for getting meaningful results, which were inspected manually. **c,d**. Cryo-EM maps at a high and low contour levels showing a section of the MvirDBXN monomer (**c**) or the MperDBXN monomer (**d**) structures and their inner cavities for lipid binding.

**Supplementary Fig. 8.**
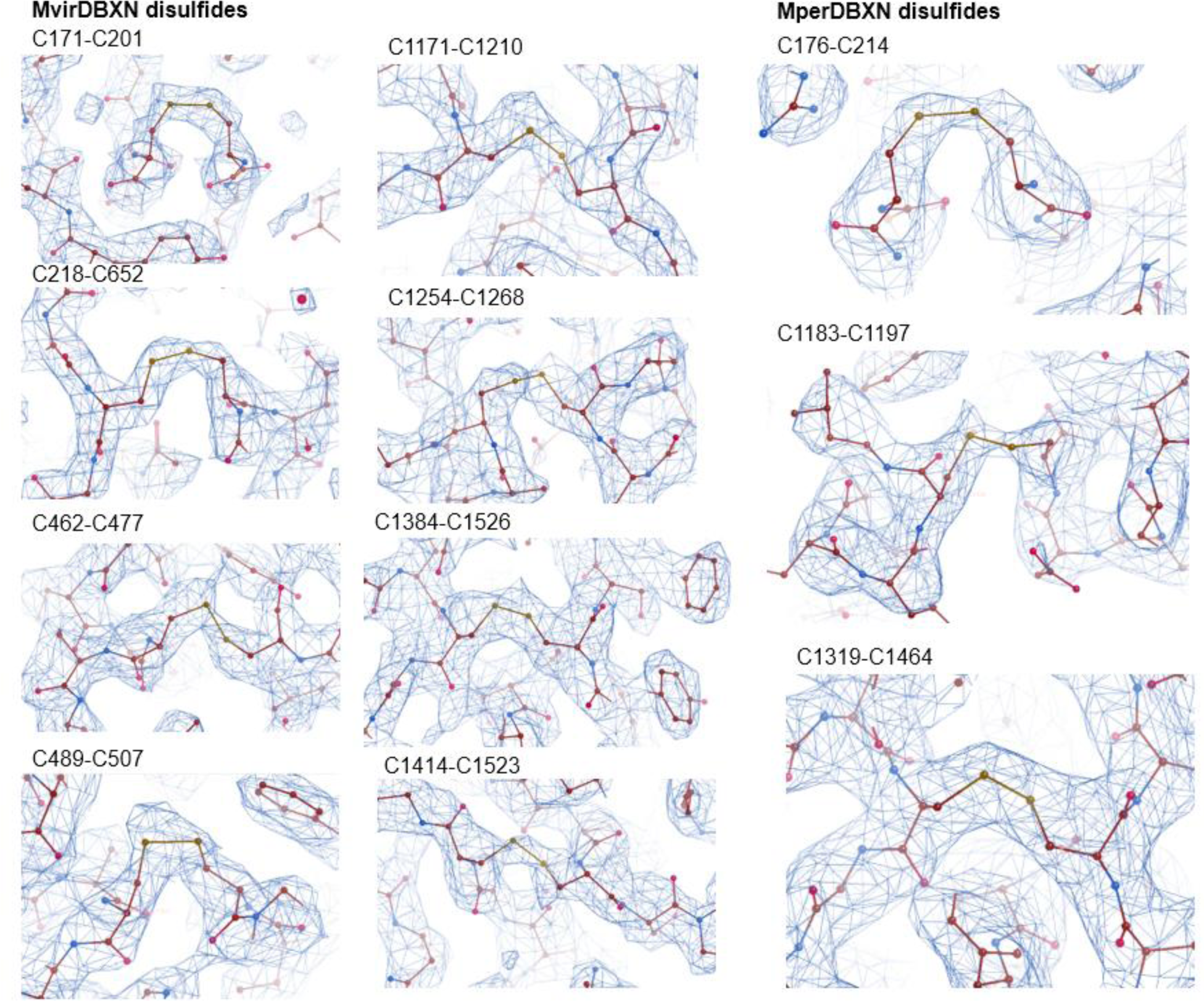
Disulfide bridges in MvirDBXN and MperDBXN. Exemplary fragments of the cryo-EM density maps are shown, the cysteine residues forming the bridges are indicated above each panel. Contour levels are 3-3.5σ. The ninth bridge in MvirDBXN, C1406-C1562, has poorer density and is not shown.

**Supplementary Fig. 9.**
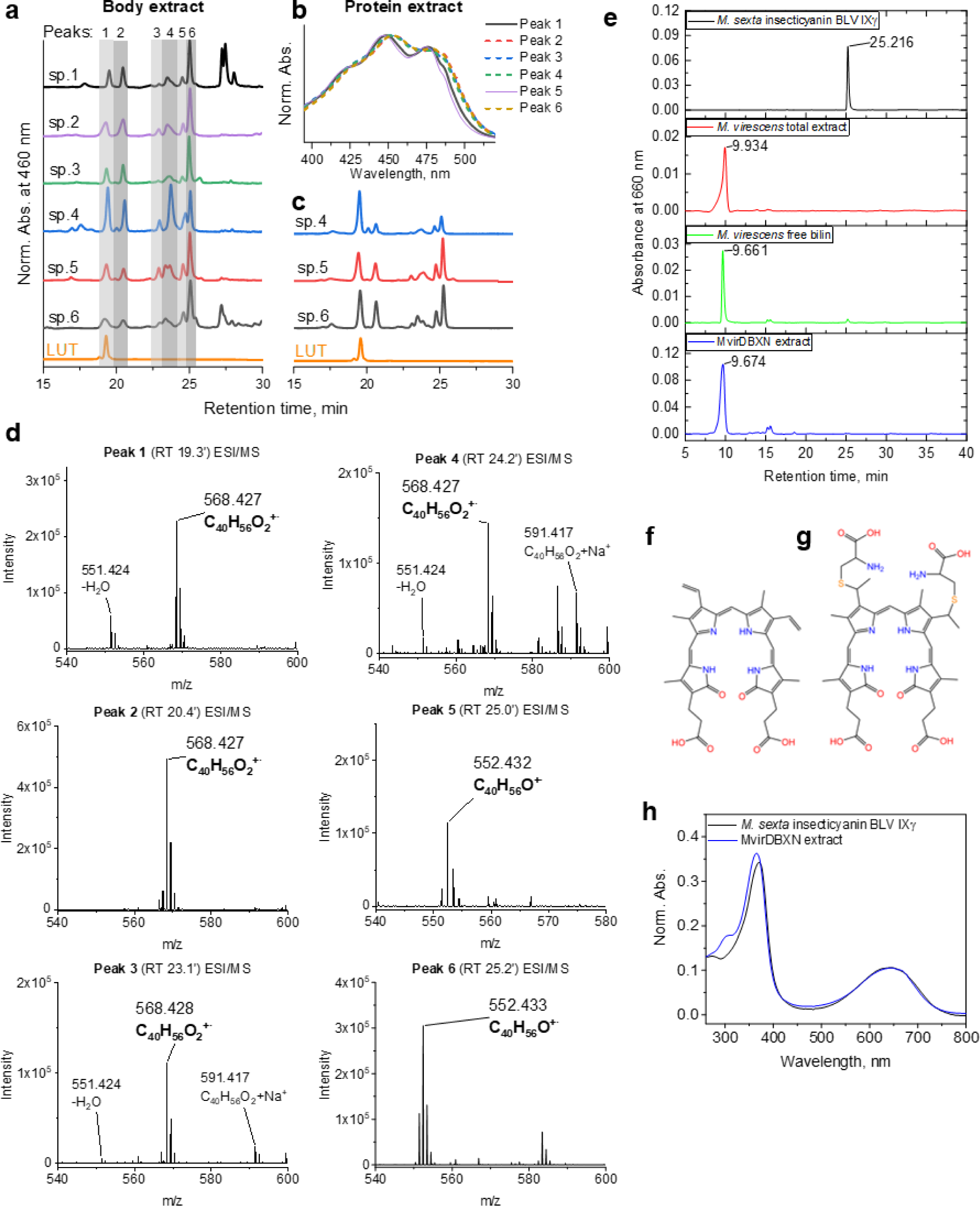
Analysis of MvirDBXN carotenoids and bilins. **a.** Reverse-phase C18 HPLC profiles of carotenoid extracts from six spider specimens (sp.1-sp.6), each showing six common carotenoid peaks 1-6, additionally analyzed by mass spectrometry. Peaks at ∼27 min were occasionally found in spider specimens and apparently corresponded to some dietary hydrophobic carotenoids, which were not analyzed here. The lowest profile corresponds to the lutein standard (LUT). **b**. Absorption spectra of carotenoids eluting in peaks 1-6 presented in panel a. **c**. HPLC profiles of carotenoid extracts prepared from MvirDBXN samples purified from three individual spider specimens whose carotenoid content in the bodies is presented in the lower three profiles in panel a. Note the changed ratio of the peak amplitudes, especially for the peak 1 to peak 6, in the MvirDBXN samples relative to those in the body extracts. **d**. Mass spectra corresponding to peaks 1-6 and indicating that peaks 1 and 2 are doubly hydroxylated xanthophylls lutein and some isomer of zeaxanthin (because in this system zeaxanthin position is barely distinguishable from that of lutein), peaks 5 and 6 are monohydroxylated xanthophylls among which peak 6 is almost certainly β-cryptoxanthin. This is indirectly confirmed by absorption spectra presented in panel b. **e**. Reverse-phase C18 HPLC of the bilins extracted from MvirDBXN and insecticyanin from *Manduca sexta*. Bilins obtained from the total body extract from *M. virescens* and unbound bilin of *M. virescens* obtained as late-eluting soluble fraction on SEC during MvirDBXN isolation are demonstrated for comparison. **f,g**. Structures of *M. sexta* biliverdin IXγ extracted from insecticyanin (**f**) and dicysteinyl biliverdin IXγ from MvirDBXN (**g**). **h**. Absorption spectra of the two bilins presented in panels f and g.

**Supplementary Fig. 10.**
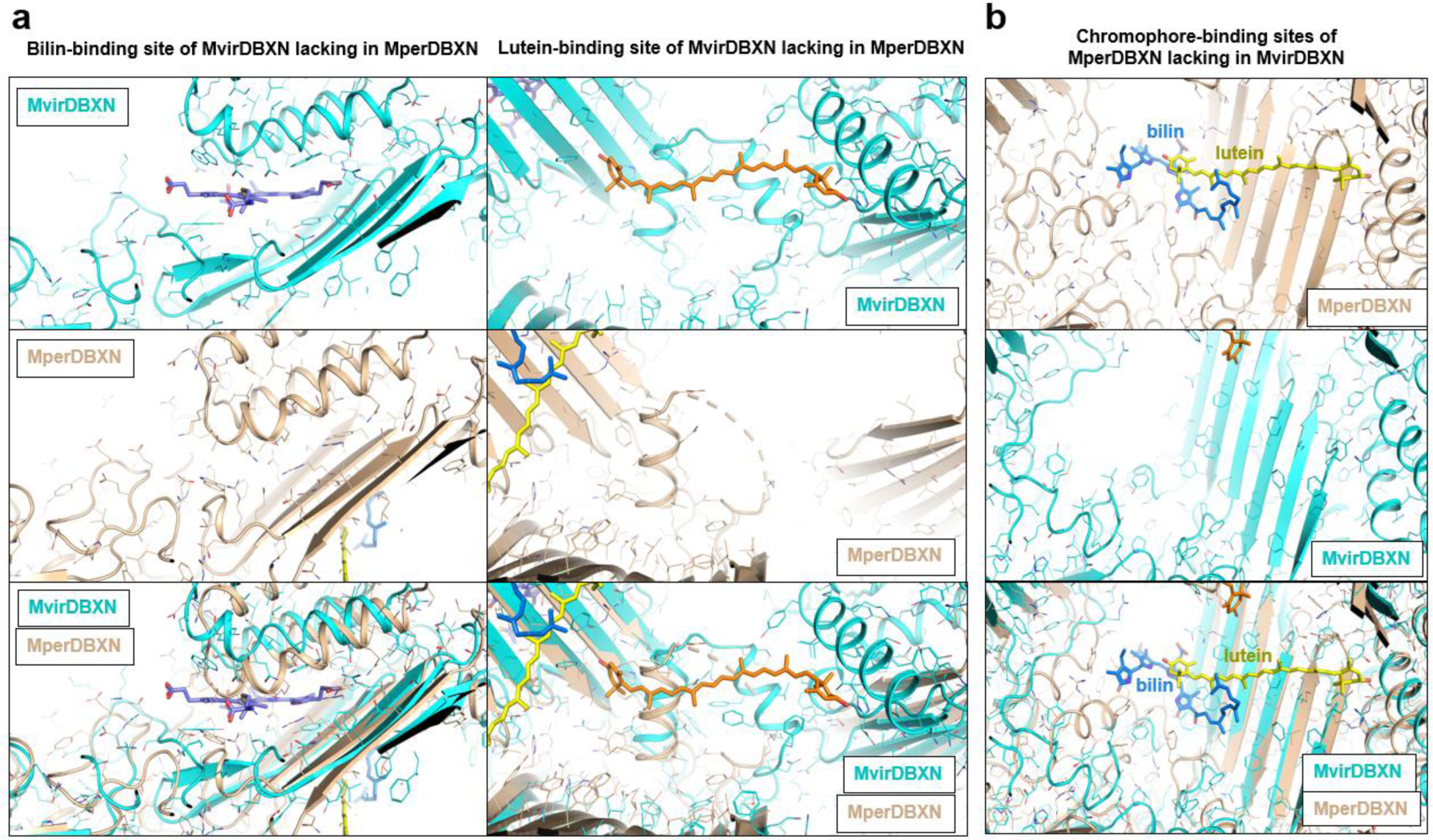
Chromophore-binding sites of MvirDBXN are not present in MperDBXN and vice versa. **a**. Organization of the bilin (left column) and lutein (right column) binding sites of MvirDBXN (top row). The bilin-binding pocket and the lutein-binding helix-loop-helix structure of MvirDBXN are not present in MperDBXN (middle row). Note the substantial difference of the secondary structure positions in the vicinity of the chromophore-binding sites within the two DBXNs as shown in the bottom panels (overlay, bottom). The two proteins were superimposed over one subunit for clarity. Part of the region in the MperDBXN cavity is not resolved in the cryo-EM structure (dashed line). Blue and yellow sticks show the actual position of bilin and lutein in the MperDBXN structure. Note the different position and orientation of lutein in the two cavities. **b**. MperDBXN cavity showing positions of only bilin and lutein (top panel). The same view for MvirDBXN (middle panel) and overlay of the two proteins (bottom panel). Note the substantial rearrangement of the secondary structures on both ends of the region and the presence of mostly aliphatic side chains in MperDBXN or mostly aromatic side chains in MvirDBXN, incompatible with binding of MperDBXN chromophores at the equivalent region in the MvirDBXN cavity. Orange sticks show the position of MvirDBXN lutein (heteroatom coloring).

**Supplementary Movie 1**. Cryo-EM maps and chromophore-binding sites in MvirDBXN and MperDBXN.

